# Human bone marrow assembloids sustain hematopoietic progenitors within a dynamic stromal-vascular niche

**DOI:** 10.64898/2026.12.09.772260

**Authors:** Marcela García-Jiménez, Mario Ruiz Pérez, Gerardo Cedillo-Servin, Lauren Shechtman, Serine Avagyan, Inês Oliveira, Inês Deus, Catarina A. Custódio, Keita Ito, Sandra Hofmann, João F. Mano, Matthias Lutolf, Jeroen P. Roose, Miguel Castilho

## Abstract

The bone marrow niche regulates hematopoietic stem and progenitor cell (HSPC) fate through coordinated interactions among stromal, vascular, and extracellular matrix components. However, current adult stem cell-derived bone marrow assembloid (ASC-derived BMA) models fail to sustain these niche elements beyond short-term culture limiting their utility for studying dynamic hematopoietic regulation. Here, we present an ASC-derived BMA platform that preserves endothelial network architecture, stromal heterogeneity, and hematopoietic progenitor diversity for at least 21 days. By improving endothelial growth medium supplementation and seeding cell density, we extend endothelial network stability threefold beyond prior systems, enabling longitudinal analysis of cellular remodeling within the human bone marrow niche. High-dimensional spectral flow cytometry reveals dynamic remodeling of mesenchymal and endothelial cell subpopulations, including CD146⁺ perivascular-associated and Nestin⁺ stromal phenotypes, and identifies coordinated shifts in cell states over time. CD34⁺ hematopoietic stem and progenitor cells (HSPCs) integrated into BMAs and persisted over 21 days, while matched suspension cultures declined 4-fold. Importantly, compared with conventional HSPC liquid expansion (LE) cultures, our ASC-derived BMAs sustain early hematopoietic progenitors long-term and support broader differentiation including rare common lymphoid (CLP) and granulocyte-monocyte (GMP) progenitor subsets depleted under cytokine-driven conditions. Furthermore, we introduce a Human Methacryloyl Placenta (hPCMA) hydrogel as a xeno-free extracellular matrix (ECM) compatible with adult BMAs, preserving hematopoietic cellular diversity for at least 21 days. Thus, our ASC-derived BMA provides an accessible, reproducible, and scalable platform that captures diverse hematopoietic cell subsets, enabling the study of niche-dependent hematopoiesis and unique perspectives for preclinical therapeutic evaluation.

**Significance Statement:** Human blood formation (hematopoiesis) relies on continuous communication between blood-forming cells and their surrounding environment in the bone marrow. Recreating these interactions outside the body has been a longstanding challenge, limiting studies of normal blood development and disease. We developed a durable human bone marrow assembloid that sustains this cellular ecosystem for an extended period of 21 days and enables researchers to monitor how it evolves over time. The system can also be engineered to modify its local environment, providing a versatile tool to explore hematopoiesis. This work establishes a new experimental platform for studying human bone marrow biology, disease mechanisms, and therapeutic responses.

## Introduction

The bone marrow (BM) is the main site of human adult hematopoiesis, where a complex niche supports the maintenance and differentiation of hematopoietic stem cells (HSCs). HSCs, although rare (0.01–0.04% of total BM cellular composition), sustain lifelong production of all blood and immune cells lineages in a process known as hematopoiesis (1, 2). Hematopoiesis was traditionally regarded as a hierarchical process in which HSCs generate multipotent progenitors (MPPs) via discrete binary lineage decisions (3). Recent single-cell analyses instead support a continuum model in which progenitor differentiation consists of heterogeneous, plastic cell states shaped by coordinated niche-derived signals, and reciprocal hematopoietic feedback (3–7).

*In vivo*, the BM niche actively shapes HSC behavior through coordinated signals from non-hematopoietic cell types, extracellular matrix components, and soluble factors (2, 8). Mesenchymal stromal cells (MSCs), such as Nestin⁺ cells and related CXCL12-abundant reticular- and LepR⁺-populations, are key BM niche cells; these cells produce essential factors like Stem Cell Factor (SCF) and CXCL12 that regulate HSC self-renewal, quiescence, and hematopoiesis (9–12). Endothelial cells (ECs) provide complementary support at the vascular interface, delivering membrane-bound cues including Notch ligands (Jagged-1) that orchestrate HSC homing, migration, and spatial positioning through selectins, integrin ligands, and chemokine gradients (13–16). Third, beyond these cellular cues, the BM extracellular matrix (ECM), composed of collagens, fibronectin, laminins, and proteoglycans, regulates HSC behavior through integrin-mediated adhesion, growth factor sequestration, and biophysical signals such as matrix stiffness (17).

Most of the mechanistic knowledge of the BM niche derives from murine models. Species-specific differences in niche composition and HSC regulation (2, 18, 19) therefore restrict the translational value of current models. To obtain mechanistic insights into human HSC biology and hematopoiesis, reliable *in vitro* BM models that integrate these intricate cellular and non-cellular cues are needed. Ideally, such models enable studies on human, niche-dependent hematopoietic processes and preclinical therapeutic evaluation, as increasingly recognized by regulatory frameworks such as the FDA Modernization Act 2.0.

Several *in vitro* platforms have been developed to model the BM in controlled settings ranging from multicellular co-cultures of MSCs and endothelial cells in natural or semisynthetic scaffolds (22–24), to perfusion bioreactors (25, 26), and microfluidic BM-on-chip systems (27). Despite these advances, most systems face two major limitations: (1) hematopoietic output is often maintained through exogenous cytokine supplementation rather than endogenous niche-derived regulation, resulting in biased hematopoietic lineage skewing (26). (2) Reliance on matrices, including animal-derived (Matrigel), single-component (collagen, fibrin), or bioinert (alginate) scaffolds fail to recapitulate the composition and complexity of human BM ECM.

Bone marrow organoids (BMO) and bone marrow assembloids (BMA) have recently emerged to address these limitations. Both systems rely on the self-organization of stromal, vascular, and hematopoietic compartments and broadly fall into two categories. Human induced pluripotent stem cell (hiPSC)-derived BMO typically involve mesodermal induction and maturation within 3D ECM-like matrices (20, 28–30), with recent models achieving lymphoid and myeloid progenitors (29). However, these systems require complex multistep protocols and often retain fetal-like hematopoietic signatures (31). BMA are adult stem cell (ASC)-derived and combine mesenchymal stem cells (MSC), human umbilical vein endothelial cells (HUVEC), and hematopoietic stem and progenitor cells (HSPC) in one-week assembloids (32). ASC-derived BMAs require minimal handling of commercially available or patient-derived cells and have the potential to enable studies of age- and disease-specific changes in both the niche and hematopoietic compartments. However, short-lived endothelial networks (32) thus far limit longitudinal studies of HSPC differentiation in health and disease, and cellular phenotypes within ASC-derived BMAs remain incompletely characterized. Through bioengineering-guided optimization of the initial ASC-derived BMA prototype (32), we successfully established prolonged BMA cultures and performed high-dimensional phenotypic analyses that characterize temporal changes in MSC-, HUVEC-, and HSPC-compartments. Critically, these BMA lack the above mentioned, lineage-skewing exogenous cytokine supplementation, yet HSPC thrive within the HUVEC network of these BMA. Lastly, to mimic a matrix-rich, human ECM with physiological stiffness, we incorporated a tunable human placental extracellular matrix (hPCMA) hydrogel (33), and characterized BMA encapsulated in hPCMA.

## Results

### Optimization of self-assembled bone marrow mesenchymal-endothelial aggregates (BM-MEA)

To generate a 3D culture capturing stromal-vascular architecture and supporting long-term persistence of human adult HSPCs, we first established and optimized multicellular aggregates composed of human BM-derived MSCs and HUVECs, hereafter referred as BM-MEA (BM mesenchymal-endothelial aggregates), in non-adhesive PEG-based microwells (400 µm diameter) (Fig. 1A). As foundational growth media for these BM-MEA, we started with a medium previously shown to support the stromal niche (32, 34) (Fig. 1B). Consistent with prototype data (32), both MSC-only and 75:25 MSC:HUVEC mixtures formed centrally located spherical BM-MEA after 48 hours, with virtually every microwell seeded with 500 cells containing a BM-MEA (Fig. 1C).

**Figure 1.**
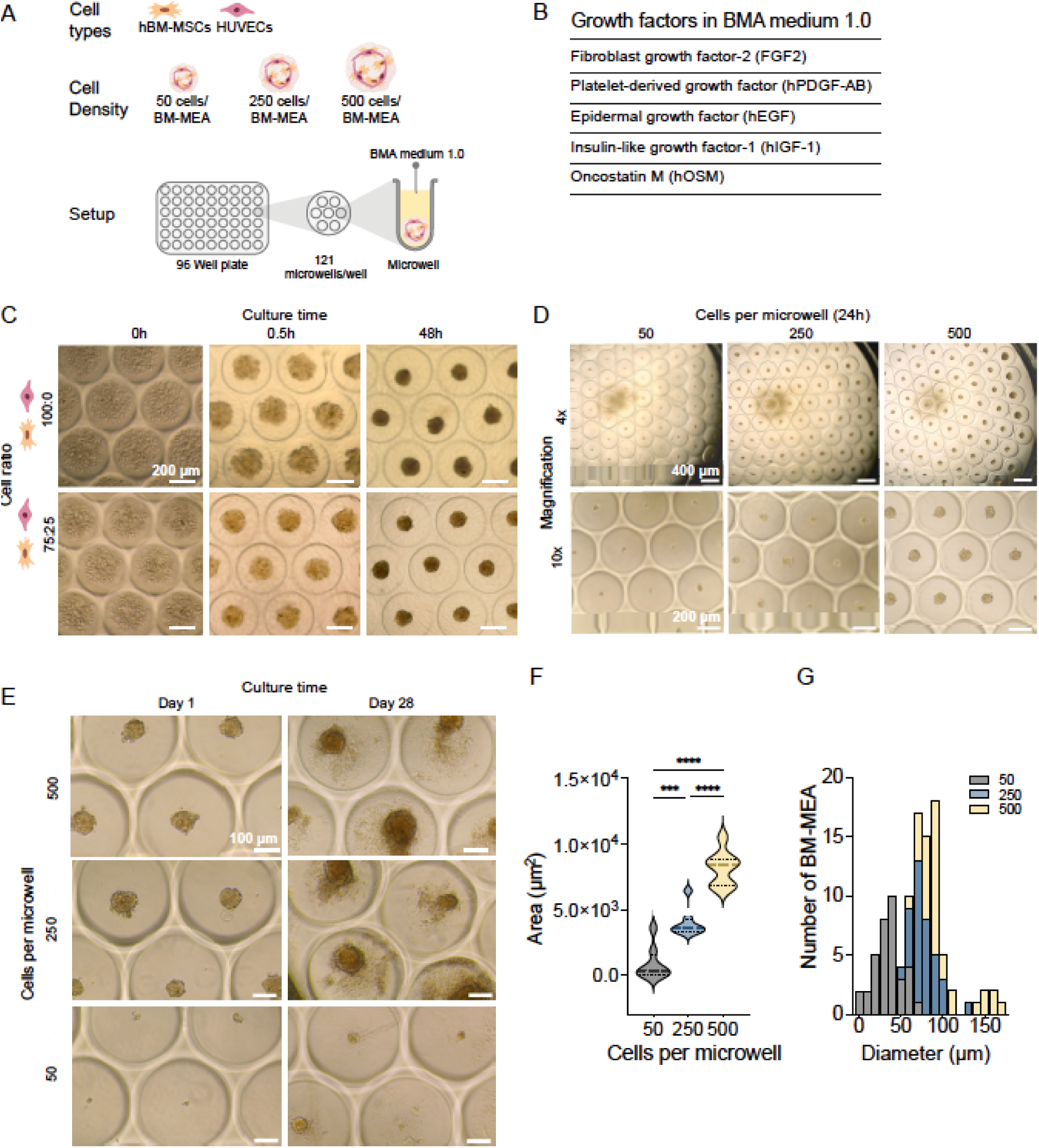
Self-assembled bone marrow mesenchymal-endothelial aggregates (BM-MEA). (A) Schematic of BM-MEA formation in microwell plates using hBM-MSCs and HUVECs at different cell densities. (B) Growth factors present in BMA medium 1.0. (C) Representative brightfield images of aggregate formation over time (0 h, 0.5 h, 48 h) of MSC-only (100:0, top) and MSC:HUVEC (75:25, bottom), 500 cells per microwell. Scale bars: 200 µm. (D) Brightfield images of BM-MEA formation after 24 h at different seeding densities (50, 250 and 500 cells per microwell). Scale bars: 4×: 400 µm; 10×: 200 µm. (E) Representative brightfield images of 75:25 MSC:HUVEC BM-MEAs at 500, 250 and 50 cells per microwell on day 1 and day 28 (4 weeks) of culture (from 3 independent experiments). Scale bars: 100 µm. (F) BM-MEA area 24 h after seeding at three densities, shown as violin plots (n = 8 aggregates per group, from 3 independent experiments; dashed line, median; dotted lines, the quartiles). Statistical significance was assessed by one-way ANOVA with Tukey’s multiple comparisons test. *P < 0.05, **P < 0.01, ***P < 0.001 and ****P < 0.0001. (G) Size distribution of BM-MEA diameters 24 h after seeding at the three densities (n = 35 aggregates per group from 3 independent experiments); coefficients of variation: 48.9%, 19.9% and 28.7% for 50, 250 and 500 cells per microwell, respectively.

Next, we identified the lowest seeding cell density that still yielded uniform and reproducible BM-MEA Seeding densities of 250 or 500 cells per microwell generated uniform aggregates that remained stable for up to 28 days, whereas 50 cells per microwell frequently produced empty wells and inconsistent aggregates (Fig. 1D, E; Fig. S1). We quantified BM-MEA size and uniformity; BM-MEA formed from 500 cells exhibited a larger mean area of 8160 µm² at 24 hours, compared to 3960 µm² for 250-cell BM-MEA (Fig. 1F), but also showed greater variability in diameter (Fig. 1G). 250-cell BM-MEA were most uniform (coefficient of variation, CV = 19.9%), and more reproducible than the 500-cell and 50-cell aggregates (CV = 28.7% and 48.9%, respectively). We therefore selected 250 and 500 cells per microwell for subsequent experiments. Notably, our BM-MEA remained structurally stable for up to 28 days (Fig. 1E), substantially extending the culture window reported for prior ASC-derived systems (32).

### Long-term preservation of CD31⁺ endothelial networks in bone marrow assembloids (BMA)

Endothelial networks in the prototype ASC-derived BMA (bone marrow assembloids), deteriorated within 7 days (32). We hypothesized that supplementing the original BMA medium (1.0) with endothelial growth factors would prolong network stability and enable longitudinal studies of niche remodeling and hematopoiesis. We tested two formulations, medium 2.0 and 3.0, using BMA medium 1.0 as the control (Fig. 2A). To assess network stability in the presence of hematopoietic cells, we added 125 CD34⁺ HSPCs to BM-MEA on day 3 and imaged the resulting BMA by confocal microscopy (Fig. 2B). By day 5, CD31⁺ networks formed in all three media at both initial seeding densities (250 and 500 cells per microwell, Fig. 2C). Over time, networks became less organized in media 1.0 and 2.0, whereas medium 3.0 maintained clearly discernible CD31⁺ networks through day 21 (Fig. 2D, Fig. S2).

**Figure 2.**
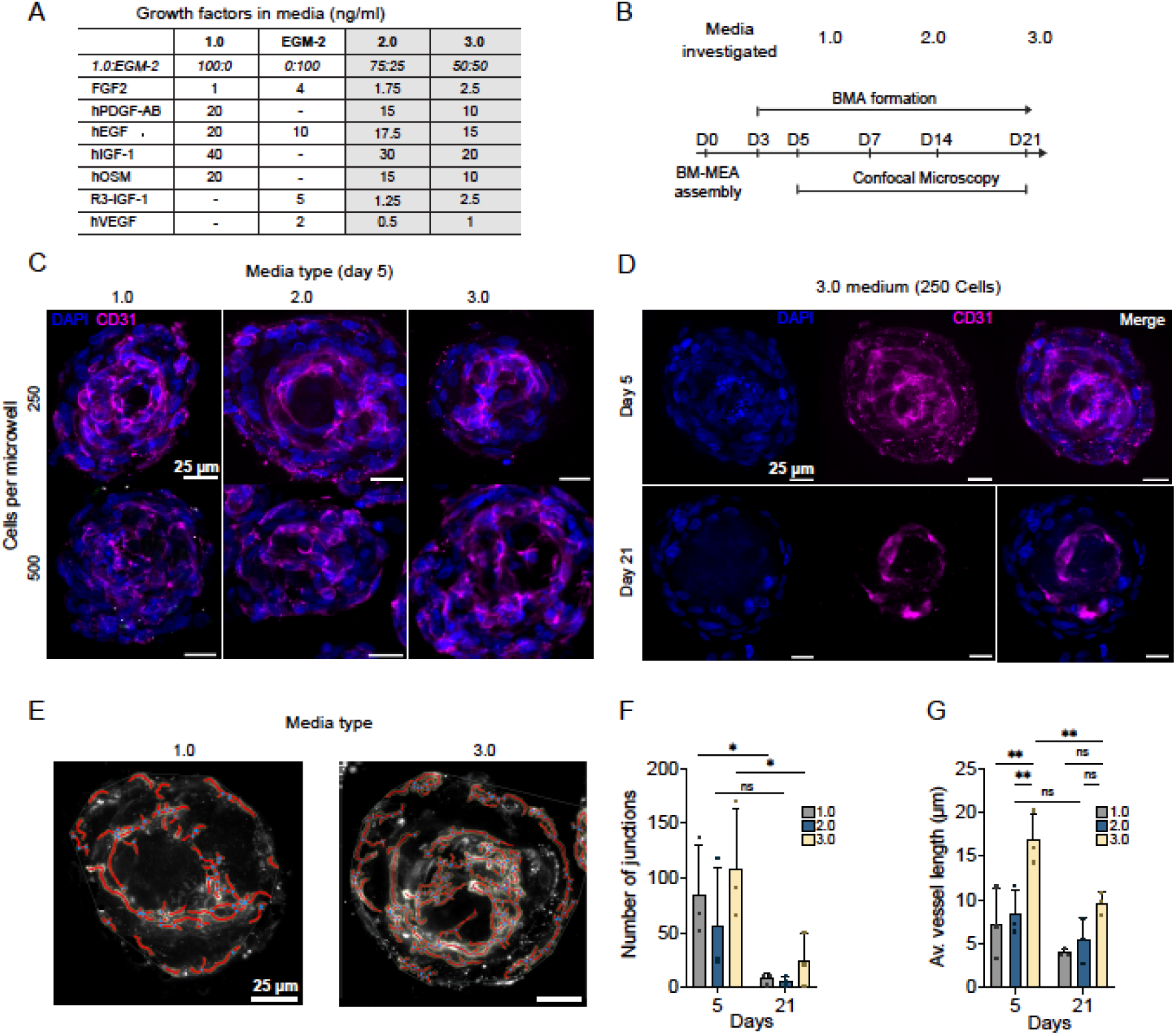
Long-term preservation of CD31⁺ endothelial networks in BMA through growth factor supplementation. (A) Growth factor concentrations in EGM-2, BMA medium 1.0, 2.0, and 3.0 conditions. (B) Schematic illustrating bone marrow assembloid (BMA) formation, media conditions investigated and confocal microscopy timepoints. (C) Representative confocal images of CD31⁺ endothelial structures in BMA formed with 250 (top) and 500 cells per microwell (bottom) under each media condition at day 5. Scale bars: 25 µm. (D) Representative confocal images of 250 cells per microwell BMA cultured in medium 3.0 at day 5 (top) and day 21 (bottom), showing DAPI, CD31 and merged projections. Scale bars: 25 µm. (E) Representative AngioTool masks of one assembloid cultured in 1.0 (left) and 3.0 (right) medium. Scale bars: 25 µm. AngioTool quantification of (F) number of junctions and (G) average vessel length in BMA cultured under indicated media conditions at days 5 and 21. Data show mean ± SD (n = 3 BMA per condition and timepoint from three independent experiments). Significance was tested by two-way ANOVA with Tukey’s multiple comparisons test. *P < 0.05 and **P < 0.01; ns, not significant.

To quantify the HUVEC network, we performed morphometric analyses (Fig. 2E–G). AngioTool-assisted quantitation of cell junctions revealed a general decline over time, with no significant differences between media compositions (Fig. 2F). By contrast, media composition significantly influenced average vessel length (Fig. 2G), as BMAs grown in medium 3.0 showed longer vessel length than in media 1.0 and 2.0 at day 5 (Fig. 2G), indicating that the selected vascular-supportive factors contribute to the formation of longer endothelial structures. By day 21, these CD31^+^ networks appeared to converge across conditions, consistent with progression toward a more stabilized endothelial architecture. Thus, despite convergence at day 21, organized networks remained discernible only in medium 3.0 (Fig. 2D, Fig. S2), indicating that supplementation primarily preserves network architecture rather than increasing endothelial content. Based on these results, medium 3.0 and a seeding density of 250 cells per microwell were selected for all downstream experiments.

### Bone marrow assembloids support HSPC homing, niche integration, and prolonged persistence

To understand whether medium 3.0 and the sustained stromal-vascular architecture impact the persistence and spatial organization of hematopoietic cells in our BMAs, we seeded carboxyfluorescein succinimidyl ester (CFSE)-labeled CD34^+^ HSPCs on top of the BM-MEA at day 3 and tracked them by confocal microscopy and spectral flow cytometry. Because medium 3.0 does not contain exogenously added factors, such as SCF, to sustain HSPCs, we compared BMA to liquid suspension cultures of exclusive HSPCs maintained in medium 3.0 as control (Fig. 3A).

**Figure 3.**
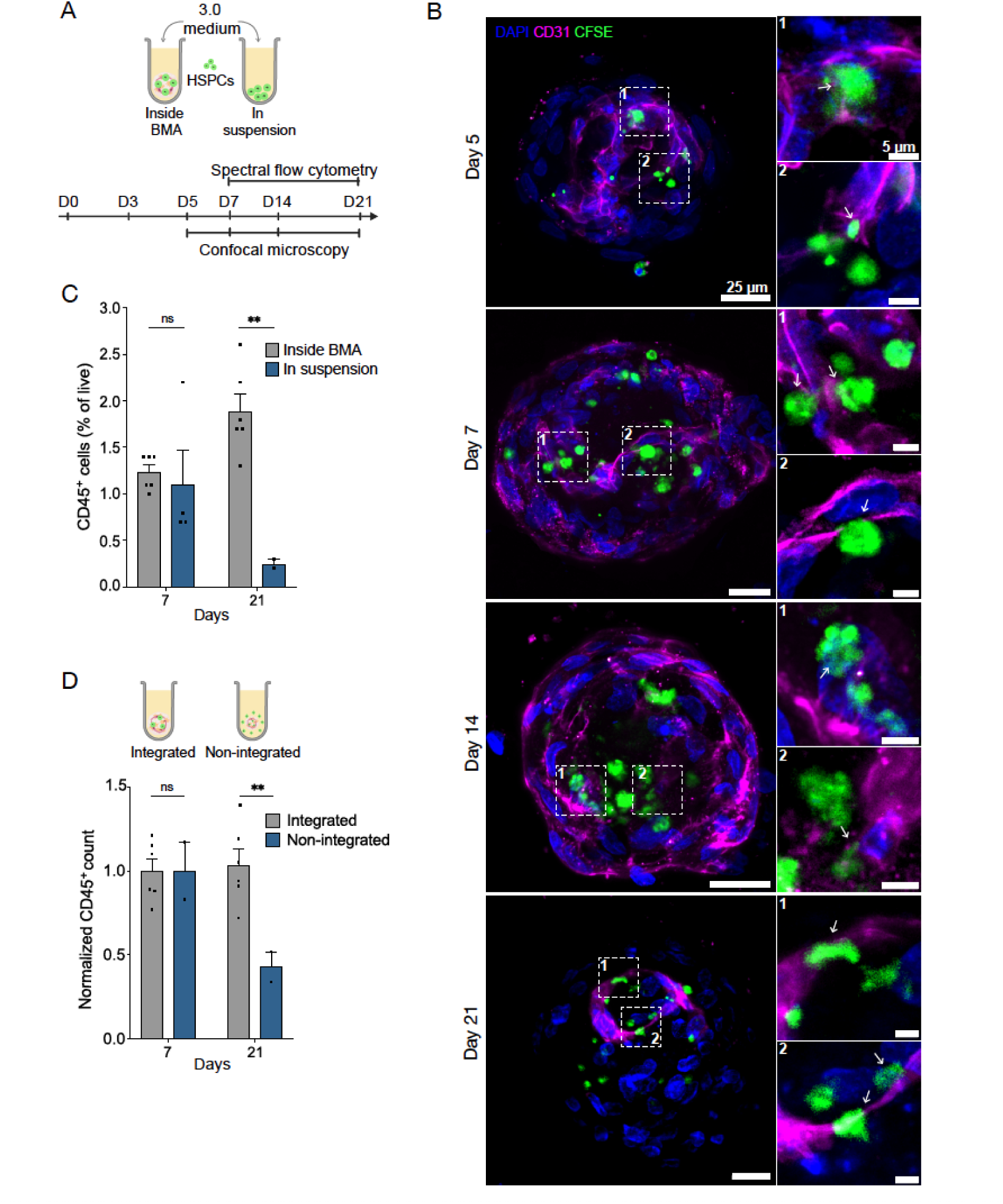
Bone marrow assembloids support HSPC homing, niche integration, and prolonged persistence. (A) Experimental design comparing HSPCs cultured inside BMA with HSPCs maintained in suspension in medium 3.0. (B) Representative confocal images of BMA over time (days 5, 7, 14, 21) showing CFSE-labeled HSPCs (green), CD31⁺ endothelial structures (magenta), and nuclei (DAPI, blue). Dashed boxes indicate magnified regions, highlighting the spatial proximity of CFSE⁺ HSPCs to CD31⁺ structures. Scale bars left: 25 µm, right: 5 µm. (C) Percentage of CD45⁺ cells among live cells cultured in BMAs versus matched suspension cultures at days 7 and 21. Data are mean ± SD. BMAs: n = 6 replicates/timepoint (3 per experiment). Suspension: n = 4 (day 7) and n = 2 (day 21: extensive cell death precluded per-well analysis, and cells from all replicate wells within each experiment were pooled for flow cytometry, yielding one pooled sample per independent experiment (n = 2 biological replicates from 2 independent experiments)). Significance was tested by two-way ANOVA, interaction P = 0.0063 with Šídák’s multiple comparisons, day 7 BMA vs suspension P = 0.88 (ns); day 21 BMA vs suspension P = 0.0011. (D) Integrated and non-integrated CD45^+^ cells normalized to the respective day 7 mean. Integrated fraction: n = 6 per timepoint (3 replicates/experiment). Non-integrated fraction: n = 2 per timepoint (one pooled sample per experiment due to cell death). Significance was tested by two-way ANOVA with Šídák’s multiple-comparison test, interaction P = 0.0255; day 7 P > 0.99 (ns); day 21 P = 0.0072 (**). **P < 0.01.

Spectral flow cytometry of dissociated BMAs showed that the proportion of CD45⁺ hematopoietic cells among live cells resident within BMAs was comparable to suspension cultures by day 7. By day 21, CD45⁺ cells declined more than 4-fold in suspension cultures, whereas BMA displayed a 1.5-fold increase between days 7 and 21 (Fig. 3C), suggesting that the 3D BMA microenvironment provides some type of niche able to support hematopoietic cells. In support of this notion, confocal imaging revealed that CFSE-labeled HSPCs integrated into the BMAs core and resided there with frequent clustering and adjacency to CD31⁺ networks (Fig. 3B; Fig. S3A-C; suppl. Movie 1). In support of BMAs providing essential BM niche factors, we observed higher counts of integrated CD45⁺ cells through day 21, than non-integrated cells (Fig. 3D). Together, these findings demonstrate that our BMA self-assemble into a 3D structure that promotes HSPC chemoattraction and retention for at least 21 days.

### Dynamic stromal and vascular niche complexity in bone marrow assembloids

Recent iPSC-derived BMO systems have revealed considerable stromal diversity, including mesenchymal and endothelial subpopulations resembling native BM architecture (20, 29), but equivalent characterization of ASC-derived BMA has been lacking. We used high-dimensional spectral flow cytometry panels encompassing markers for endothelial, mesenchymal, and hematopoietic identity to deeply characterize dynamic cell compositions in BMA. We first focused on the stromal niche, by gate-exclusion of hematopoietic cells (CD45⁺CD144⁻), and interrogated and enumerated endothelial cell (EC) (CD45⁻CD144⁺), and mesenchymal stem cell (MSC) (CD45⁻CD144⁻) compartments (Fig. 4A, Fig. S4). Assessing days 7 and 21 BMA, MSC-derived cells were the dominant population but declined 1.5-fold, while HUVEC and CD45⁺ hematopoietic cells remained unchanged (Fig. 4B). Unsupervised clustering of the collective total of our BMAs revealed the general diversity of the three major compartments: mesenchymal, endothelial and hematopoietic (Fig. 4C).

**Figure 4.**
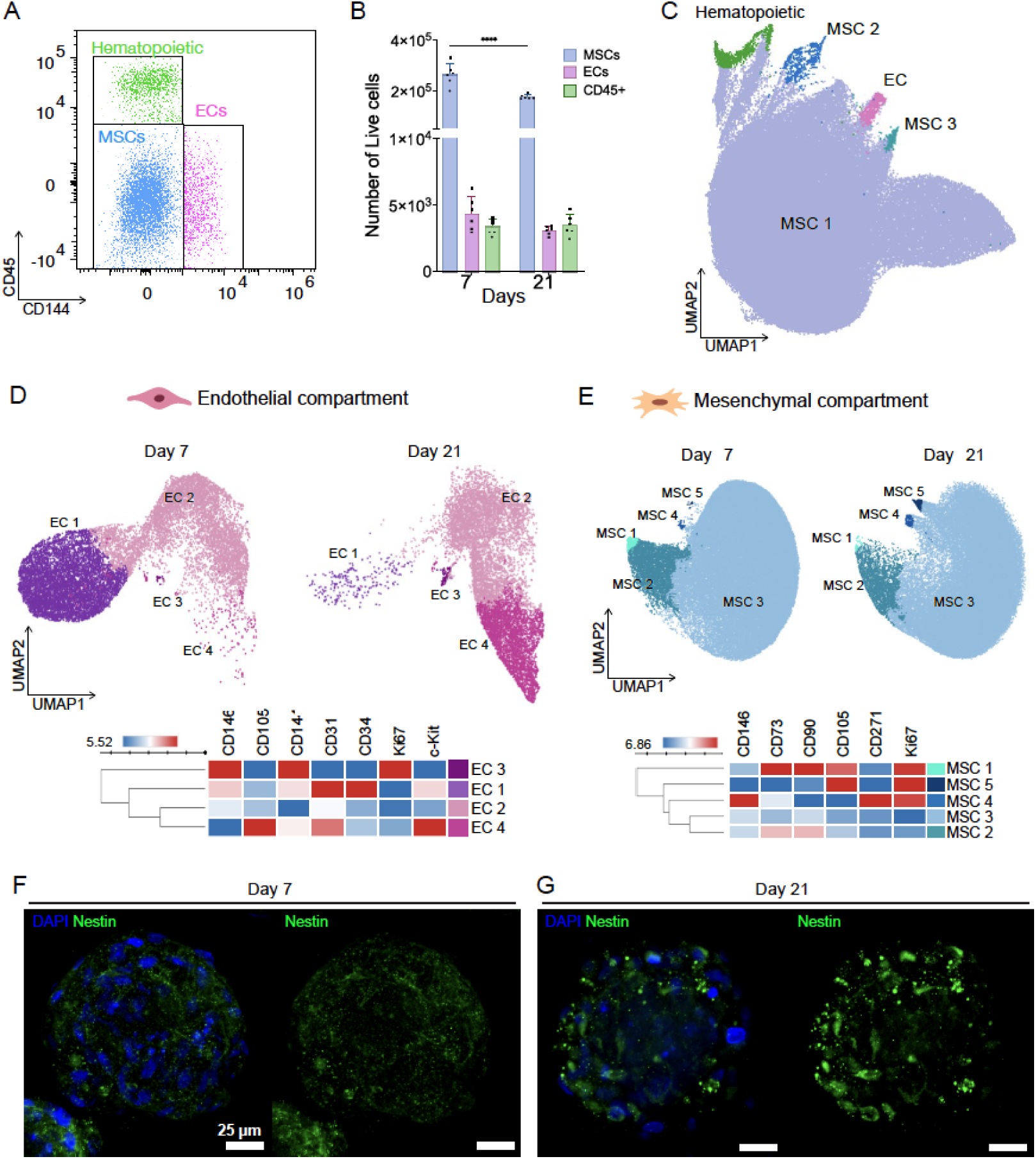
Bone marrow assembloids preserve stromal and vascular niche complexity over time. (A) CD45/CD144 gate used for the analysis of samples. (B) Quantification of mesenchymal, endothelial and hematopoietic cells in day 7 and day 21 BMA. Data are mean ± SD, n = 6 replicates per timepoint (3 per experiment). Significance was tested by two-way ANOVA with Tukey’s multiple comparisons test. *P < 0.05, **P < 0.01, ***P < 0.001 and ****P < 0.0001. (C) Uniform Manifold Approximation and Projection (UMAP) visualization of cells from dissociated BMAs at days 7 and 21, showing the hematopoietic, endothelial, and mesenchymal compartments (150,000 cells; 12,500 cells per sample after equal sampling). (D) UMAP of re-clustered endothelial cells at days 7 and 21 with heatmap showing hierarchical clustering of EC populations using indicated canonical markers (41,272 cells). (E) UMAP of the re-clustered MSC subpopulations with heatmap showing hierarchical clustering based on indicated marker expression. (150,000 MSCs; 12,500 cells per sample after equal sampling). Immunofluorescence images showing nuclei (DAPI, blue) and Nestin⁺ (green) cells within BMAs at day (F) 7 and (G) day 21. Scale bar: 25 µm.

Re-clustering the endothelial compartment, we observed four subpopulations (EC1-EC4) with varying expression levels and combinations of EC and functional markers, CD31, CD34, CD144, CD146, CD105, Ki67 and c-Kit (Fig. 4D). CD34 and CD31, two markers canonically enriched in endothelial progenitor cells with classical tip-cell/sprouting endothelial signature (35), were highly co-expressed in EC1. CD146 (MCAM) is a junction-associated adhesion molecule (36, 37) that was highly expressed together with Ki67 in rare EC3, suggestive of an activated, junction-remodeling, proliferating EC3 subset. CD105 (endoglin), a marker for vascular remodeling and angiogenesis, was exclusively expressed in EC4. Dynamically, the progenitor cluster (EC1) was more abundant earlier during culture, while the mature EC cluster (EC4) was enriched at later timepoint. EC2 remained relatively constant over time and displayed intermediate expression of all markers, corresponding to baseline endothelium cell phenotype. Thus, during BMA culture in medium 3.0, the HUVEC compartment shifted in a dynamic fashion.

Within the CD45⁻CD144⁻ stromal compartment, we identified five mesenchymal stromal cell (MSC) subsets based on differential expression of CD146, CD105, CD73, CD90, CD271, and Ki67 (Fig. 4E). CD73, an ectoenzyme, and CD90 (Thy-1), a regulator of mesenchymal cell adhesion and migration, are canonical markers of cultured human MSCs (41). MSC1 and MSC2 were enriched for both markers and for the proliferation-associated marker Ki67, with the strongest expression in MSC1. CD146 (MCAM), an adhesion molecule expressed by perivascular stromal progenitors that can organize a hematopoietic microenvironment in human bone marrow, distinguished MSC4. CD105 (endoglin), a TGF-β co-receptor that modulates differentiation in human stromal cells (44), was highly expressed in MSC5 alongside Ki67, consistent with a cycling stromal phenotype. MSC3, the predominant subset, showed generally low to intermediate marker expression. Between days 7 and 21, MSC1 and MSC2 declined in relative abundance, while CD146-enriched MSC4 and CD105-high, Ki67-high MSC5 emerged by day 21, indicating a shift in stromal composition over time (Fig. 4E).

Nestin^+^ MSCs have been linked to HSC maintenance and homing in the BM (45, 46). We therefore asked whether our BMA retained stromal phenotypes associated with HSPC support. Confocal imaging revealed heterogeneous Nestin^+^ structures in day 7 and 21 BMA (Fig. 4F, G). Collectively, our data indicate that our BMA platform with medium 3.0 enables dynamic remodeling of a heterogeneous stromal niche over 21 days of culture.

### Bone marrow assembloids support multilineage differentiation and rare progenitor states

Conventional cytokine-based liquid expansion (LE) cultures are widely used to maintain CD34⁺ HSPCs, but bias lineage output toward the myeloid lineage and, as such, reduce phenotypic diversity over time. Causal factors are non-physiological concentrations of exogenously added cytokines, missing factors, and absent spatial or support cues. We therefore compared differentiation trajectories of the same CD34⁺ HSPC donor cells; seeded either in BMA with medium 3.0 or in LE supplemented with human stem cell factor (SCF), interleukin 6 (IL-6), human thrombopoietin (TPO) and FMS-like tyrosine kinase 3 ligand (Flt3L), at days 7 and 21 (Fig. 5A). We resolved hematopoietic cell subsets that are part of the continuum in the BM (Fig. 5B), using our high-dimensional spectral flow panel (Fig. 5C). Joint embedding and re-clustering of the CD45⁺CD144⁻ hematopoietic compartment identified nine progenitor populations spanning early HSPCs to lineage-primed states (Fig. 5D; Fig. S4).

**Figure 5.**
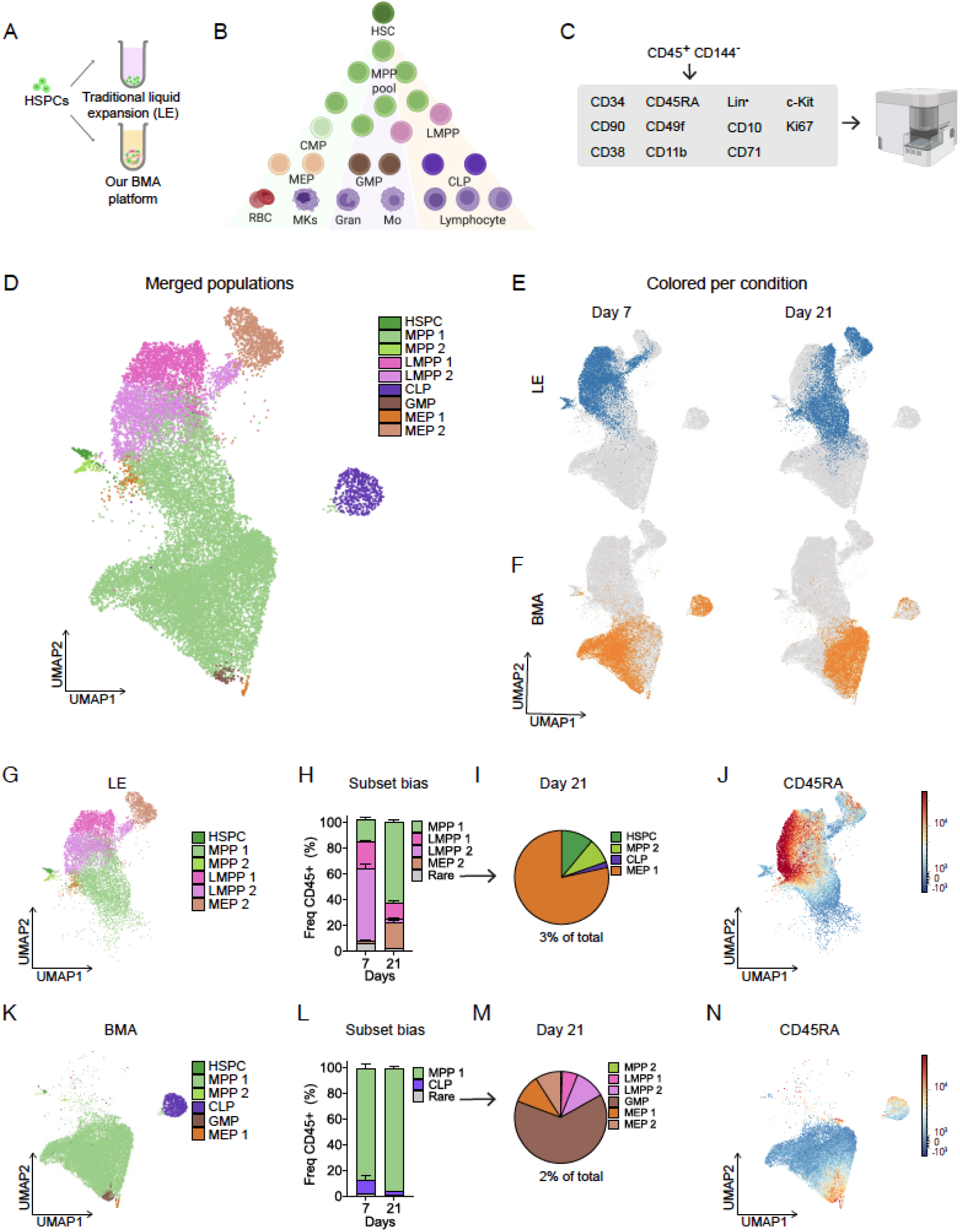
Integrated HSPCs within bone marrow assembloids maintain an early progenitor state. (A) Schematic of the two conditions analyzed: HSPCs cultured inside BMAs and the control group grown in suspension with traditional liquid expansion (LE) medium. (B) Schematic of the human hematopoietic hierarchy used to annotate progenitor populations. (C) Spectral flow cytometry panel used to define hematopoietic progenitors among CD45⁺CD144⁻ cells (gating strategy in Supp. Fig. 4). (D) Combined UMAP visualization of CD45⁺CD144⁻ cells from BMAs and LE cultures colored by annotated population. (E, F) Cells from (E) LE (blue) and (F) BMA (orange) cultures at days 7 and 21, overlaid on the combined UMAP (grey). (G) UMAP of LE-derived hematopoietic cells from days 7 and 21 combined, with (H) frequencies of progenitor subsets among CD45^+^ cells and (I) composition of “rare” fraction at day 21. (J) CD45RA expression in LE-derived hematopoietic cells. (K) UMAP of BMA-derived hematopoietic cells from days 7 and 21 combined, with (L) frequencies of progenitor subsets among CD45^+^ cells and (M) composition of “rare” fraction at day 21. (N) CD45RA expression in BMA-derived hematopoietic cells. In (H) and (L), low-frequency subsets are grouped as "Rare"; the percentage below each pie chart in (I) and (M) gives the size of the rare fraction as a percentage of total CD45⁺CD144⁻ cells. UMAPs in (G) and (K) list the populations resolved; populations too infrequent to be visible there are shown only in (I) and (M). In total, 49,782 CD45⁺CD144⁻ cells from two independent experiments were analyzed, downsampled to a maximum of 2,600 cells per sample. Data in (H) and (L) are mean ± SD; LE: n = 4 per timepoint (2 per experiment), BMA: n = 6 per timepoint (3 per experiment).

Two-dimensional projection of BMA and LE cultures at day 7 and 21 point to very distinct differentiation trajectories between cytokine-supported LE and self-organizing BMA conditions that lack exogenously hematopoietic factors or cytokines (Fig. 5E-F). At day 7, LE cultures were dominated by an early emergence of LMPP 1 and LMPP 2 (lymphoid-primed multipotent progenitors; CD34⁺CD38⁻CD90⁻CD45RA⁺). In agreement with the reported myeloid drift in LE (47), we observed shifts toward MPP 1- and MEP 2- (megakaryocyte-erythroid progenitor cells; CD34⁺CD38^+^CD45RA^-^CD10^-^CD71^+^) clusters by day 21 (Fig. 5G-H). Analysis of rare cells (equivalent to <3% of total) in the LE cultures at day 21 revealed they were predominantly MEP 1 cells and MPP 2, with some rare HSPC but very few CLP (Common lymphoid progenitors; Fig. 5G-I).

By contrast, BMA supported a higher proportion of cells with an MPP1-like phenotype, consistent with an early multipotent progenitor state near the HSC compartment, as well as a minor fraction of CLP at day 7 (Fig. 5K-L). Remarkably, this high MPP1 fraction was sustained over the next 14 days, indicating that BMA mimic a BM niche that sustains this early progenitor population without strong differentiation cues. The rare cell populations in BMA at day 21 were diverse and distinct from those in LE (Figs. 5M, 5N). MPP1-like cells in BMA expressed less CD45RA than their counterparts in LE cultures (Figs. 5J, 5N), consistent with the CD45RA-low phenotype of early multipotent progenitors. Together, these findings demonstrate that BMAs sustain a less differentiated HSPC compartment while supporting a broader range of lineage-committed populations than cytokine-driven LE cultures.

### A fully human placenta-derived hydrogel as ECM for bone marrow assembloids culture

Our BMA model is capable of self-organizing without requiring an exogenous ECM and sustain early progenitors and rare populations without the addition of hematopoietic cytokines. However, in the native BM, the ECM regulates HSC behavior through integrin-mediated adhesion, growth factor sequestration, and biophysical signals such as matrix stiffness. Additionally, an ECM is required to integrate BMAs in perfused and biofabricated platforms. A hydrogel holds the microtissues in defined positions, allows nutrient and waste diffusion, and provides spatial control over the construct geometry and local stiffness. Most BM organoid/assembloid platforms are based on the use of Matrigel derived from Engelbreth-Holm-Swarm mouse tumor matrix that is abundant in laminin, collagen IV, and heparan-sulfate. Matrigel provides a useful ECM-like environment, but its murine tumor origin, poorly defined composition, and limited tunability create obvious constraints for building increasingly physiological human BM models. Therefore, to investigate hematopoietic diversity in our BMA in the presence of ECM cues, we integrated our BMA in a photocrosslinkable hydrogel derived from methacrylated decellularized placenta (hPCMA) (Fig. 6A, B), an ethically sourced, perinatal tissue.

**Figure 6.**
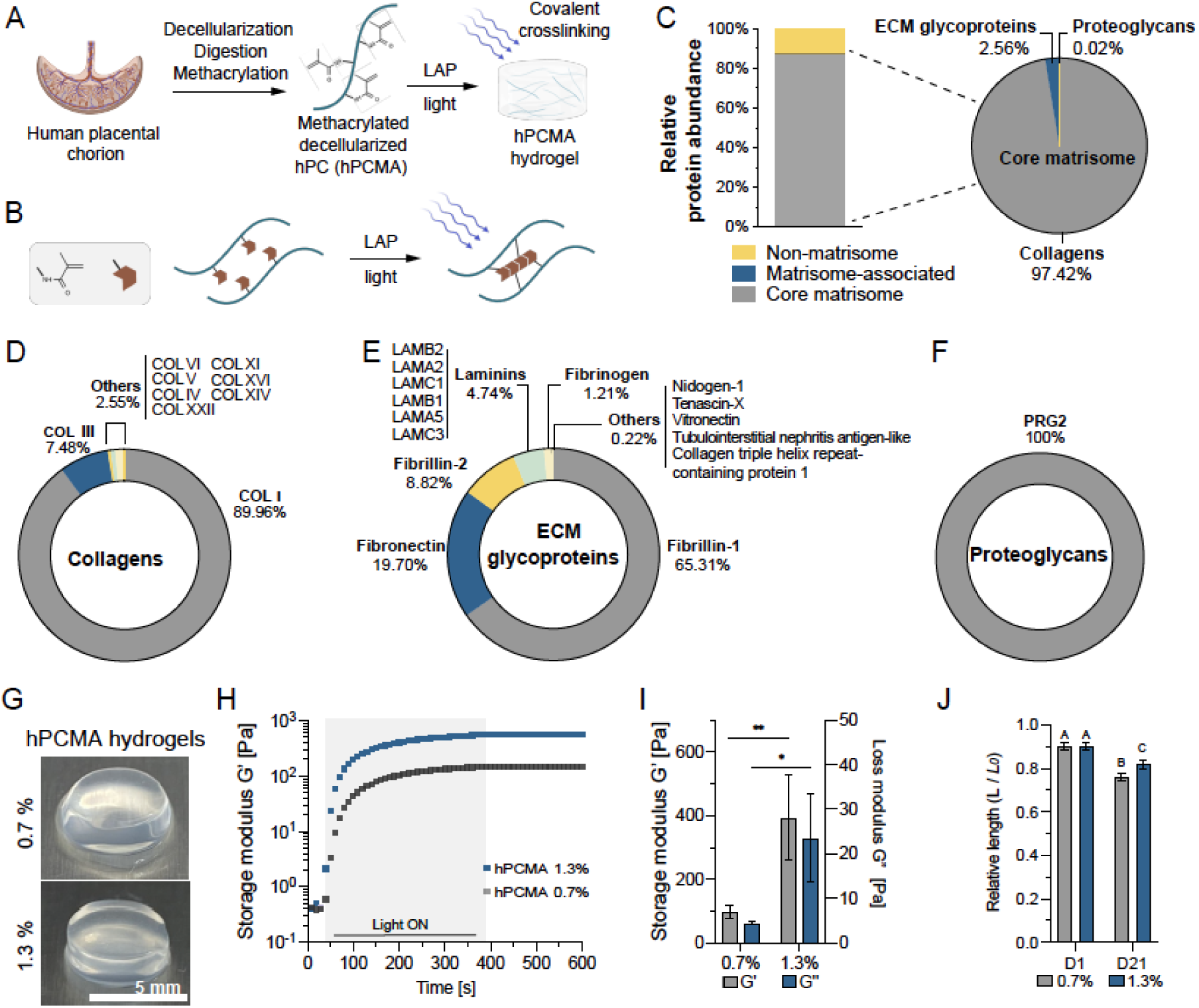
A fully human placenta derived hydrogel as ECM for bone marrow assembloid culture. (A) Schematic of hPCMA production from human placental chorion by decellularization, digestion and methacrylation, followed by photocrosslinking into hydrogels. (B) Schematic of light-induced covalent crosslinking of hPCMA in the presence of LAP. (C) Proteomic composition of hPCMA showing the relative abundance of core matrisome, matrisome-associated, and non-matrisome proteins and the distribution of core matrisome proteins into collagens, ECM glycoproteins, and proteoglycans. (D-F) Relative abundance of (D) collagens, (E) ECM glycoproteins, and (F) proteoglycans detected in hPCMA. (G) Representative photos of hydrogels formed using 0.7% and 1.3% (w/v) hPCMA at day 1. Scale bar: 5 mm. (H) Photorheological time sweep of storage modulus (G′) during light-induced crosslinking of 0.7% and 1.3% (w/v) hPCMA. Shaded area, light exposure. (I) Storage (G′) and loss (G″) moduli of 0.7% and 1.3% (w/v) hPCMA hydrogels. Significance was assessed by unpaired t-test for each modulus, n = 3-4 gels per condition. (J) Relative side length (L/L₀) of 0.7% and 1.3% (w/v) hPCMA hydrogels at days 1 and 21, normalized to the side length of the casting mold (L₀), n = 6-7 gels per condition. Bars with different letters are significantly different (two-way ANOVA with Tukey’s test, P < 0.05). Data in (I) and (J) are mean ± SD. (I) *P <0.05, **P <0.01.

Proteomic profiling of the hPCMA identified a predominance of core matrisome proteins, with collagens accounting for 97.42% of the total core matrisome abundance, followed by ECM glycoproteins (2.56%) and proteoglycans (0.02%) (Fig. 6C). Collagens type I and III were the most abundant and collagen IV, V, VI, XI, XIV, XVI, and XXII, were also detected (Fig. 6D). The ECM glycoprotein fraction comprised fibrillins (FBN1/FBN2), fibronectin (FN1), laminins and fibrinogen, as well as nidogen-1 (NID1), tenascin-X (TNXB), and vitronectin (VTN) (Fig. 6E). Additionally, Proteoglycan 2 (PRG2) was identified within the proteoglycan category (Fig. 6F). Importantly, the presence of collagens, fibronectin and laminin in hPCMA more closely reflects the diversity of proteins described in the BM (13, 52, 54).

In the native BM, HSPCs reside within a soft and mechanically heterogeneous microenvironment whose properties vary across distinct niche regions (54). To identify an hPCMA formulation compatible with BMA culture, we characterized the gelation kinetics, mechanical properties, and dimensional stability of hydrogels prepared at two different concentrations: 0.7% and 1.3% (w/v). Hydrogels were produced with well-defined shapes by light-induced crosslinking of hPCMA precursor solutions (Fig. 6G; Fig. S5A). Gelation was faster in solutions with higher hPCMA concentration, as measured by half-polymerization time (118 s for 0.7% and 101 s for 1.3% hPCMA) (Fig. S5B). Both concentrations reached a storage modulus plateau at 6 min, indicating full gelation (Fig. 6H). With irradiation time fixed at 6 min, the mean storage modulus increased four-fold with hPCMA concentration, from 98.0 ± 22.2 Pa in 0.7% hPCMA to 393 ± 134 Pa in 1.3% hPCMA (Fig. 6I). Loss moduli increased in parallel. Accordingly, we found no significant difference in the viscous-to-elastic modulus ratio between the two hPCMA concentrations (mean tan δ = 0.047 for 0.7% hPCMA and 0.058 for 1.3% hPCMA), indicating that stiffness can be tuned over this range without a detectable change in the viscoelastic character of the gels (Fig. S5C). Further, we compared the dimensional stability of 0.7% and 1.3% (w/v) hPCMA hydrogels over 21 days at 37 °C (Figs. 6J, S5A). By day 1, both formulations had contracted by approximately 10% relative to the casting mold. By day 21, the 1.3% hydrogels retained a significantly greater fraction of their original side length than the 0.7% hydrogels (Fig. 6J). Based on this greater dimensional stability, we selected the 1.3% formulation for subsequent BMA encapsulation experiments.

### hPCMA-encapsulated BMA preserve hematopoietic progenitor subsets

As a proof of concept for future bone marrow assembloids with a tunable human extracellular matrix, we tested whether hPCMA-encapsulated BMAs could sustain hematopoietic progenitors. BMAs were generated in medium 3.0 as before and encapsulated in hPCMA hydrogel (1.3% w/v) followed by characterization with confocal microscopy and spectral flow cytometry at days 10 and 21 (Fig. 7A). Encapsulated BMAs adopted two distinct morphologies: spheroidal aggregates that retained a compact architecture and branching, CD31- and CFSE- stromal cells with elongated actin-rich projections extending into the hydrogel (Fig. 7B, C). Both morphologies sustained CFSE⁺ HSPCs and CD31⁺ EC through day 21 of culture.

**Figure 7.**
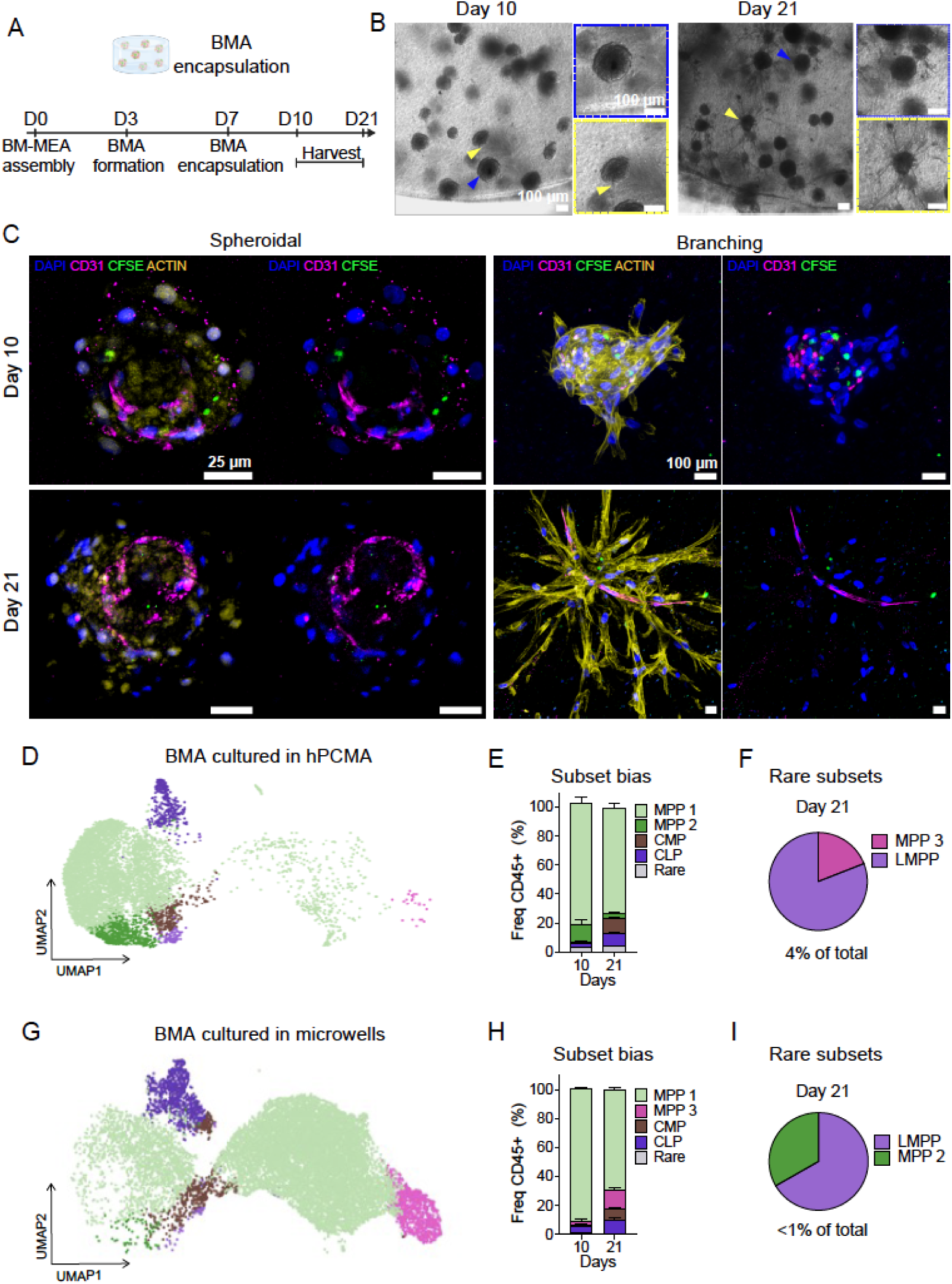
hPCMA-encapsulated bone marrow assembloids preserve hematopoietic progenitor states and diversity in lineage potential. (A) Experimental workflow for BMA encapsulation in 1.3% (w/v) hPCMA at day 7 analyzed at days 10 and 21. (B) Representative brightfield images of hPCMA-encapsulated BMAs at days 10 and 21. Colored arrows indicate regions shown at higher magnification highlighting spheroidal (blue) and branching (yellow) morphology within the hydrogel. Scale bars: 100 µm. (C) Representative immunofluorescence images of spheroidal and branching morphologies at days 10 and 21, showing nuclei (DAPI, blue), CD31⁺ endothelial structures (magenta), CFSE-labeled HSPC-derived cells (green), and actin (yellow). Scale bars: spheroidal 25 µm, branching 100 µm. Images are representatives of two independent experiments. (D) UMAP of hematopoietic cells from hPCMA-encapsulated BMAs at days 10 and 21 combined, with (E) quantification of progenitor subset frequencies and (F) composition of rare subsets at day 21. (G) UMAP of hematopoietic cells from non-encapsulated BMAs cultured in microwells at days 10 and 21 combined, with (H) quantification of progenitor subset frequencies and (I) composition of rare subsets at day 21. 36,550 cells analyzed. Data in (E) and (H) are mean ± SD.

Quantification of subset frequencies revealed that MPP1-like cells remained the dominant progenitor population at days 10 and 21 in both hPCMA-encapsulated BMA and unencapsulated microwell BMAs controls, while slightly more differentiated common myeloid and common lymphoid progenitor subsets became more apparent over time (Figs. 7D–I). These findings provide proof of concept that encapsulation in a human placenta-derived ECM hydrogel is compatible with sustaining early multipotent and diverse lineage-associated progenitor populations through day 21. This proof of concept lays the groundwork for next-generation bone marrow assembloids that capture the complexity of the human extracellular matrix and allow its effects on the marrow niche to be tested.

## Discussion

*In vivo,* the BM niche regulates HSPCs through orchestrated interactions among stromal, vascular, and extracellular matrix components. However, reproducing these interactions *in vitro* remains challenging since long-term maintenance of multiple niche compartments within a single human model has been difficult. Here, we present an ASC-derived BMA platform that maintains a heterogeneous stromal-vascular niche together with multiple hematopoietic progenitor states, including lymphoid progenitors, for at least 21 days without exogenous supplementation of commonly used hematopoietic cytokines. By extending the culture window beyond that of previously reported ASC-derived BMAs, our system enables longitudinal investigation of niche and hematopoietic dynamics within a human multicellular microenvironment.

Recent BMO and BMA models have substantially advanced the study of human hematopoiesis by incorporating increasing levels of cellular complexity. However, important limitations remain. Although hiPSC-derived BMOs can achieve remarkable cellular diversity, they require extended differentiation protocols (55) and do not retain donor-specific characteristics due to cellular reprogramming (56). In contrast, ASC-derived BMAs preserve features of the native niche but have remained constrained by limited culture duration and incomplete characterization of niche dynamics over time. Our platform addresses these limitations through a modular assembly strategy using commercially available or patient-derived cells and is further bioengineered with a fully human extracellular matrix.

The extended culture window and our spectral flow technology enabled deep characterization in a dynamic fashion. We observed that hematopoietic cells persisted within BMAs in the same medium 3.0 in which cells cultured in suspension rapidly declined. Neither system received hematopoietic cytokine supplementation. Thus, niche-derived signals generated within the BMAs contribute to hematopoietic maintenance. Importantly, our BMAs supported both the preservation of an early progenitor compartment and the emergence of downstream progenitors. MPP 1 cells remained the dominant population throughout culture, whereas CLPs were detected from day 7 onward. In contrast, cytokine-driven liquid expansion cultures displayed the previously reported myeloid lineage bias (48). We also characterized the dynamic changes within the endothelial and mesenchymal compartments, which suggested progressive vascular maturation and transition from stem-associated and proliferative phenotypes toward perivascular populations, respectively. The persistence of heterogeneous Nestin⁺ structures throughout culture further support the maintenance of stromal phenotypes associated with HSPC regulation. Together, these findings show that our BMAs support maintenance of a reservoir of early progenitor cells with a broader spectrum of hematopoietic differentiation, within a dynamic microenvironment characterized by continuous vascular, stromal, and hematopoietic remodeling.

The incorporation of hPCMA further demonstrates that ASC-derived BMAs can be integrated within a fully human extracellular matrix while preserving key hematopoietic features. Beyond increasing biological relevance, the use of a human-derived matrix provides a framework for future biofabrication strategies in which extracellular matrix composition, architecture, and biophysical properties can be independently tuned to influence niche function. These features provide a tractable system for mechanistic studies of niche-dependent hematopoiesis and establish a foundation for future disease modeling and biofabrication applications. While our system captures important aspects of bone marrow niche composition and temporal remodeling, further studies will be valuable to establish its functional and molecular fidelity. Our findings support the capacity of this platform to maintain hematopoietic progenitor populations over long-term culture. Functional validation of HSPC self-renewal and multilineage potential through serial transplantation and colony-forming assays is a natural next step. Spectral flow cytometry allowed robust quantitative characterization of defined populations across conditions. Complementing this with single-cell transcriptomics will further resolve niche composition and population dynamics.

Finally, the modular nature of our platform provides multiple opportunities for further refinement. Niche cell composition, differentiation state, extracellular matrix architecture, oxygen tension, and perfusion-induced mechanical cues could be systematically tuned to investigate their effects on stem cell fate. Our system is also easily adaptable to disease modeling by incorporating patient-derived cells, enabling investigation of disorders such as leukemia within a fully human and potentially personalized microenvironment. These advances position ASC-derived BMAs as a versatile platform for studying human hematopoiesis, dissecting niche-dependent mechanisms of disease, and evaluating therapeutic interventions.

## Materials and Methods

### Cell culture

hMSCs were isolated from human bone marrow of a healthy adult male donor (1M0125, Lonza, USA; collected under their institutional guidelines and with informed consent; experiments were performed at Eindhoven University of Technology according to Dutch occupational health legislation) and characterized as previously described (57). hMSCs were cryopreserved in fetal bovine serum (FBS, Serana Europe GmbH, Germany) containing 10% dimethyl sulfoxide (DMSO) until use in experiments. Thawed hMSCs (passage 3-4) were collected in high-glucose Dulbecco’s Modified Eagle’s Medium (DMEM) with L-glutamine (hg-DMEM, 41966, Gibco) before seeding (2.5 × 10³ cells cm⁻²) and expansion until confluent (7–10 days) in hg-DMEM supplemented with 10% FBS, 100 U mL⁻¹ penicillin and 100 U mL⁻¹ streptomycin (P/S, Gibco), 1× MEM non-essential amino acids (NEAA, Gibco) and 1 ng mL⁻¹ recombinant human basic fibroblast growth factor (bFGF, PeproTech). When 80–100% confluent, hMSCs were dissociated using 0.05% Trypsin-EDTA (Gibco), inactivated with medium containing 10% FBS, pelleted (270 × g, 7 min), counted, and resuspended in PBS for use in experiments. HUVECs were purchased from Angio-Proteomie. Cells were thawed according to the manufacturer’s protocol and expanded in Endothelial Cell Growth Medium-2 (EGM-2, Lonza, CC-3162) until passage 3-4. At 80–90% confluency, HUVECs were detached with 0.05% Trypsin-EDTA (Gibco) and either re-plated or used for 3D culture. Cryopreservation was performed in 80% EGM-2, 10% FBS, and 10% DMSO. Human cord blood CD34⁺ progenitor cells were purchased from Lonza (2C-101) and thawed according to the manufacturer’s protocol. After recovery, cells were cultured for 3 days in StemSpan serum-free medium (StemCell Technologies) supplemented with 100 ng mL⁻¹ human stem cell factor (SCF, PeproTech), 100 ng mL⁻¹ interleukin 6 (IL-6, PeproTech), 100 ng mL⁻¹ human thrombopoietin (TPO, PeproTech), 100 ng mL⁻¹ FMS-like tyrosine kinase 3 ligand (Flt3L, PeproTech), and 20 U mL⁻¹ penicillin–streptomycin (Invitrogen) at 37 °C with 5% CO₂. Cells were pelleted (300 × g, 5 min), counted, and resuspended in each medium for use in experiments.

### Bone marrow assembloid generation

BM-MEA were produced following the protocol described by Giger et al. (2022) with modifications. On day 0, hMSCs and HUVECs were seeded at a 75:25 ratio in Gri3D 96-well plates containing 121 PEG microwells ( 400 µm) per well (SunBioscience, Switzerland) at densities of 250 or 500 cells per microwell. Aggregates were cultured in 3.0 medium, a 1:1 mixture of BMA medium and EGM-2 serum-free medium. BMA 1.0 medium consisted of DMEM/Nutrient Mixture F-12 Ham (F12, Gibco) and human endothelial SFM (Gibco) at a 1:2 (v/v) ratio, supplemented with 100 U mL⁻¹ P/S, 1× NEAA, 0.1 mM 2-mercaptoethanol (Gibco), 1× N2 (Gibco), 1× B27 supplement (Gibco), 1 ng mL⁻¹ bFGF, 20 ng mL⁻¹ recombinant human epidermal growth factor (hEGF, Chimerigen Laboratories, Switzerland), 20 ng mL⁻¹ recombinant human platelet-derived growth factor (hPDGF-AB, PeproTech), 20 ng mL⁻¹ recombinant human oncostatin M (hOSM, Gibco), 40 ng mL⁻¹ recombinant human insulin-like growth factor 1 (hIGF-1, PeproTech), and 15% chicken embryo extract (CEE, MP Biomedicals, USA). Following 1:1 mixing of 1.0 and EGM-2 media, the final growth-factor concentrations in 3.0 were 2.5 ng mL⁻¹ FGF2, 15 ng mL⁻¹ hEGF, 10 ng mL⁻¹ hPDGF-AB, 10 ng mL⁻¹ hOSM, 20 ng mL⁻¹ hIGF-1, 2.5 ng mL⁻¹ R3-IGF-1, and 1 ng mL⁻¹ hVEGF. Cultures were maintained at 37 °C and 5% CO₂ for up to 4 weeks. Every 2–3 days, 150 µL of the 200 µL culture volume was replaced with an equal volume of fresh 3.0 medium. CD34⁺ cells (125 or 250 per microwell, corresponding to 250 or 500 cells per microwell seeding densities, respectively) were added on day 3. For imaging experiments, CD34⁺ cells were labeled with CFSE cell division assay kit (Cayman, 10009853) according to the manufacturer’s instructions prior to seeding. For suspension culture controls, equivalent numbers of CD34⁺ cells were cultured in 6-well plates in either traditional expansion medium or 3.0 medium and harvested at matched timepoints. Medium was refreshed 1:1 every two to three days, following the media change schedule of BMAs. For hydrogel encapsulation experiments, BMAs were embedded in hPCMA hydrogel (1.3% w/v) as described in the Hydrogel synthesis and casting section.

### Immunofluorescence

BMAs were fixed with 4% paraformaldehyde (PFA) for 20 min, then permeabilized and incubated in blocking buffer (10% donkey or goat serum, 0.2% Triton X-100) for 2 h at room temperature on a shaker. Primary antibodies and actin diluted in blocking buffer (Supplementary Table 2) were incubated overnight at 4 °C on a shaker. BMAs were washed three times with washing buffer (0.02% Triton X-100 in PBS), followed by overnight incubation at 4 °C with corresponding secondary antibodies (Supplementary Table 3) and 4’,6-diamidino-2-phenylindole (DAPI) in blocking buffer. BMAs were washed three times for 10 min with washing buffer, transferred to imaging-bottom 96-well plates, and stored at 4 °C until imaged. Each antibody staining was performed a minimum of three times in independent wells. Secondary-only controls were run in parallel to assess non-specific binding.

### Confocal microscopy

Confocal laser scanning microscopy was performed with a Leica SP8 microscope. Images were acquired through z-scans using 20×/0.70 or 40×/0.75 objectives with optical zoom for enhanced visualization of cellular architecture. All fluorescent targets were recorded in individual spectral channels acquired in sequential mode. Spectral channel settings were chosen to optimize intensity while limiting bleed-through and background noise. Series of images were acquired to represent whole organoids in reconstructed 3D z-projections. Image acquisition was performed using Leica Application Suite (LAS) X (v.3.8) and image processing with FIJI software. Microscopy was performed at the LCTE Microscopy Facility, TU/e.

### Endothelial network quantification

Maximum intensity projections of whole-mount organoids were processed via the AngioTool 0.5 (58) to quantify total number of junctions and vessel length.

### Spectral flow cytometry

BMAs were collected in 15 mL Falcon tubes and washed twice with warm PBS. BMAs were sedimented for 5–7 min and the supernatant was aspirated to collect non-integrated cells. BMAs with and without hPCMA hydrogel were then digested in PBS containing 3 mg mL⁻¹ collagenase IV (Gibco, 17104-019), 4 mg mL⁻¹ Dispase (StemCell Technologies, 07913), and 2 mg mL⁻¹ DNase I (Roche, 11284932001) for 1 h at 37 °C with mechanical dispersion every 10–15 min using P1000 and P200 pipettes to obtain a single-cell suspension. The reaction was stopped and single cells were washed with FACS buffer (2% FBS or 1% BSA, 2 mM EDTA, 0.09% sodium azide), filtered through a FACS strainer (Falcon, 352235), and collected by centrifugation at 300 × g for 5 min together with non-integrated cells and suspension cultures.

Cells were resuspended in FACS buffer and stained for 30 min on ice in the dark with a mixture containing Fc Block (Human TruStain FcX, BioLegend), fixable viability dye eFluor 780 (FVD e780, Thermo Fisher Scientific, 65-0865-14), and surface antibodies listed in Supplementary Table 1. Cells were washed twice with FACS buffer and centrifuged at 300 × g for 5 min. Fixation and permeabilization were done using the eBioscience™ Foxp3 / Transcription Factor Staining Buffer Set (00-5523-00). Fixation buffer was added and cells were incubated for 7 min. Fixed cells were washed twice with permeabilization buffer and incubated with intracellular antibodies for 35 min at room temperature. Finally, cells were washed with FACS buffer, counting beads (Invitrogen, 01-1234-42) added and measured on a Cytek Aurora spectral flow cytometer. For suspension control cultures in 3.0 media at day 21, extensive cell death reduced viable cell yield below the minimum threshold required for per-well spectral flow cytometry analysis. Cells from all replicate wells within each independent experiment were therefore pooled prior to staining and acquisition. Each pooled sample represents one biological replicate, with n = 2 biological replicates (two independent experiments) for the day-21 suspension condition. Day-7 suspension samples retained sufficient cellularity for per-well analysis (n = 4 wells from 2 independent experiments). The corresponding BMAs samples were processed individually at both timepoints (n = 3 wells per experiment from 2 independent experiments = n = 6 per timepoint). Data were collected using SpectroFlo software (Cytek Biosciences). Gating was determined using fluorescence-minus-one controls.

### Spectral flow data analysis

Unmixed and compensated spectral flow data were exported from SpectroFlo and imported into OMIQ and FlowJo (v.10). Manual gating was performed on cellular events > singlets > live cells (FVD e780⁻). Data from two independent experiments were analyzed using equal sampling of 12,500 cells from each FCS file. A FlowSOM algorithm was used to generate a self-organizing map and dimensionality reduction was performed using uniform manifold approximation and projection (UMAP) implemented in OMIQ. In UMAP plots, individual cells were colored according to cluster identity or expression of the denoted protein of interest. Heatmaps of cluster frequencies and hierarchical clustering were generated in OMIQ. For determining frequencies of selected populations, manual gating in FlowJo was performed on cells > singlets > live cells (FVD e780⁻) > population of interest (as described in Results). Data are presented as bar graphs generated in Prism (GraphPad, v.10.6.0). Raw data and computational pipelines are available upon request.

### Hydrogel synthesis and casting

Human placental tissue (hPC) was obtained from consenting mothers through a collaboration between Casa de Saúde da Boavista (Porto, Portugal) and Metatissue – Biosolutions, Lda (Ílhavo, Portugal), in accordance with the approval of the Ethics Committee of Casa de Saúde da Boavista. Donor personal information was pseudonymized to ensure confidentiality. The tissue was processed to remove cellular and genetic content, enzymatically digested to obtain a soluble matrix, and subsequently chemically modified to produce Human Methacryloyl Placenta, hPCMA, (Metatissue, Portugal). The resulting hPCMA exhibited a high methacrylation degree (≥ 90%), as determined by o-Phthaldialdehyde (OPA) assay and used in all the experiments. Hydrogel precursor solutions were prepared with hPCMA (final concentrations of 0.7 or 1.3% w/v) and lithium phenyl-2,4,6-trimethylbenzoylphosphinate (LAP, Sigma Aldrich; 0.1% w/v) in sterile PBS. Photo-polymerization was triggered under irradiation with UV light (6 min, 36 W lamp, 365 nm wavelength, energy power 1.22 µW/cm²). For BMAs encapsulation, organoids were harvested by sedimentation in PBS, washed twice, centrifuged at 300 g, and resuspended in precursor solution containing hPCMA (1.3% w/v) and LAP (0.1% w/v). Gels were cast in circular PDMS molds (6 mm diameter, 2 mm height) and crosslinked as described above. After crosslinking, samples were transferred to a 12-well plate and cultured in 3.0 medium with media changes every two to three days. For rheological characterization, cell-free hydrogel disks were cast in circular PDMS molds (8 mm diameter, 2 mm height). After polymerization, hydrogels were equilibrated in PBS prior to testing. Hydrogels with channels were cast in square PVC molds (Tissue-Tek® cryomolds, 10 × 10 × 5 mm) into which needles of different diameters (18G, 24G, 30G) were inserted. To monitor changes in feature dimensions, cast hydrogels were incubated in PBS for 21 days and stained by immersion in methylene blue solution (0.2 mM).

### Proteomics

Each sample was processed for proteomic analysis following the solid-phase-enhanced sample-preparation (SP3) protocol and enzymatically digested with trypsin/LysC as previously described. Protein identification and quantitation were performed by nanoLC-MS/MS equipped with a Field Asymmetric Ion Mobility Spectrometry - FAIMS interface. This equipment is composed of a Vanquish Neo liquid chromatography system coupled to an Eclipse Tribrid Quadrupole, Orbitrap, Ion Trap mass spectrometer (Thermo Scientific, San Jose, CA). A total of 250 nanograms of peptides of each sample were loaded onto a trapping cartridge (PepMap Neo C18, 300 μm x 5 mm i.d., 174500, Thermo Scientific, Bremen, Germany). Next, the trap column was switched in-line to an Aurora Frontier XT 60 cm, 75 μm (AUR4-60075C18-XT) chromatographic separation column. A 116 min separation was achieved by mixing A: 0.1% FA and B: 100% ACN, 0.1% FA with the following gradient at a flow of 250 nL/min: 2 min (0% B to 4% B), 20 min (4% B to 12% B), 65 min (12% B to 28% B), 11 min (28% B to 45% B), 2 min (45% B to 85% B) and 16 min at 99% B. Subsequently, the column was equilibrated with 0% B. Data acquisition was controlled by Xcalibur 4.7 and Tune 4.2.4321 software (Thermo Scientific, Bremen, Germany). MS results were obtained following a Data Dependent Acquisition (DDA) procedure. MS acquisition was performed with the Orbitrap detector at 120 000 resolutions in positive mode, quadrupole isolation, scan range (m/z) 375-1500, RF Lens 30%, standard AGC target, maximum injection time was set to auto, 1 microscan, data type profile and without source fragmentation. FAIMS mode: standard resolution, total carrier gas flow: static 4 L/min, FAIMS CV: -45, -60 and -75 (cycle time, 1 s). Internal Mass calibration: Run-Start Easy-IC. Filters: MIPS, monoisotopic peak determination: peptide, charge state: 2-7, dynamic exclusion 30 s, intensity threshold, 2.5e4. MS/MS data acquisition parameters: quadrupole isolation window 1.6 (m/z), activation type: HCD (30% CE), detector: orbitrap, 30 000 resolution, mass range: normal, scan range mode: auto, normalized AGC target 100%, maximum injection time: 54 ms, data type centroid.

The raw data was processed using the Proteome Discoverer 3.3.1.110 software (Thermo Scientific) and searched against the UniProt database for the Homo sapiens reviewed proteome (2026_01 with 20,416 entries). A common protein contaminant list was also included in the analysis. The MSPepSearch and Sequest HT search engines were used to identify tryptic peptides. The ion mass tolerance was 10 ppm for precursor ions and 0.5 Da for fragment ions. The maximum allowed missing cleavage sites was set to two. Cysteine carbamidomethylation was defined as constant modification. Methionine oxidation, deamidation of glutamine and asparagine, peptide terminus glutamine to pyroglutamate, lysine crotonylation, and protein N-terminus acetylation, Met-loss, and Met-loss+acetyl were defined as variable modifications. Peptide confidence was set to high. The processing node Percolator was enabled with the following settings: maximum delta Cn 0.05; target FDR (strict) was set to 0.01 and target FDR (relaxed) was set to 0.05, validation based on q-value. Protein label-free quantitation was performed with the Minora feature detector node at the processing step. Precursor ions quantification was performed at the consensus step with the following parameters: inclusion of unique plus razor peptides, precursor abundance based on intensity, and normalization based on total peptide amount.

### Rheology

Photorheological measurements were performed using a rotational rheometer (Kinexus Lab+, Malvern PANalytical, UK) equipped with a UV accessory mounted on the cylinder cartridge to enable *in situ* irradiation of hPCMA precursor solutions. A 20 mm diameter stainless-steel parallel rough plate geometry was used with a gap of 0.3 mm. The hPCMA precursor solution was carefully loaded onto the lower plate, and a time sweep was conducted at a constant strain of 0.13%, within the linear viscoelastic region (LVER), for 600 s. Photopolymerization was induced using a UV curing system (Omnicure S2000, Excelitas Technologies Corp., USA) at an output intensity of 118 mW/cm^²^. The half-polymerization time (t_1/2_) was defined as the time required to reach 50% of the final storage modulus (G′_∞_), calculated as:

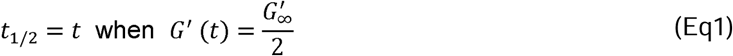

where *G’(t)* is the storage modulus at time *t*, and *G′_∞_* is the plateau storage modulus at the end of the measurement. Frequency sweep tests were performed on pre-polymerized hydrogels (8 mm diameter × 2 mm height) using an 8 mm stainless-steel parallel smooth plate geometry with a 2 mm gap and a sandblasted cartridge to prevent slippage. Measurements were conducted at a constant strain of 1%, within the LVER. Storage modulus (G′) and loss modulus (G″) values were extracted at a frequency of 1 Hz. The damping factor (tan δ) was calculated as:

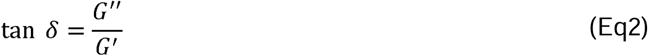

### Statistics and reproducibility

Data visualization and statistical analysis was done in GraphPad Prism v.10.6.0 software. Data were analyzed by ordinary two-way ANOVA with Tukey’s or Šídák’s multiple-comparison post-hoc test, applied as appropriate (Tukey for all-pairs comparisons across more than two groups; Šídák for predefined pairwise comparisons within rows or columns). Data are mean ± S.D. and results are referred to as statistically significant with P < 0.05 (*) and statistically highly significant with P < 0.01 (**), P < 0.001 (***) or P < 0.0001 (****) throughout the work. Flow cytometry data were analyzed in FlowJo v.10 and OMIQ software. Confocal images were processed and analyzed in Fiji.

### Data, Materials, and Software Availability

Spectral flow data and images have been deposited in data4tu.Research Data.

## Supporting information

Movie S1 3D BMA

## Acknowledgments

The authors acknowledge financial support from the Alex’ Lemonade Stand Foundation Innovator Award with main funds provided by NIH/NCI (R01 - CA187318) and support funds from a NIH/NIAID (P01 AI091580) (all to JPR), as well as the European Union through the ERC CoG (InfiniBlood - 101231661 to MC) and the Institute for Complex Molecular Systems (starting fund to MC). Further funding supporting the Roose lab came from NIH/NIDDK (1F31DK145093-01A1) and Bakar Aging Research Institute (BARI) Postdoctoral Fellowship Award – 2025. The Biomaterials Engineering and Biofabrication laboratory of MC further acknowledge funding from Health∼Holland (SLIM to MC). The authors also acknowledge the use of Claude Opus 4.8 and Claude-Sonnet 4.6 (Anthropic PBC, USA) for partial language editing of the manuscript.

## Author Contributions

M.G.J: Conceptualization, Methodology, Investigation, Formal Analysis, Writing – original draft, Visualization. M.R.P.: Formal Analysis, Writing – Reviewing and Editing. G.C.-S. Methodology, Investigation, Formal Analysis, Writing – Reviewing and Editing. – original draft. L.S. Formal Analysis, Writing – Reviewing and Editing. S.A.: Formal Analysis, Writing – Reviewing and Editing. I.O.: Investigation. I.D. Investigation, Reviewing. C.A.C.: Investigation, Reviewing, Resources. K.I: Writing – Reviewing and Editing. S.H. Writing – Reviewing and Editing. M.L.: Methodology, Writing – Reviewing and Editing. J.F.M.: Writing – Reviewing and Editing. J.P.R.: Conceptualization, Methodology, Formal Analysis, Supervision, Writing – Reviewing and Editing, Funding acquisition. M.C.: Conceptualization, Methodology, Formal Analysis, Supervision, Writing – Reviewing and Editing, Funding acquisition.

## Supplementary Figures

**Fig. S1.**
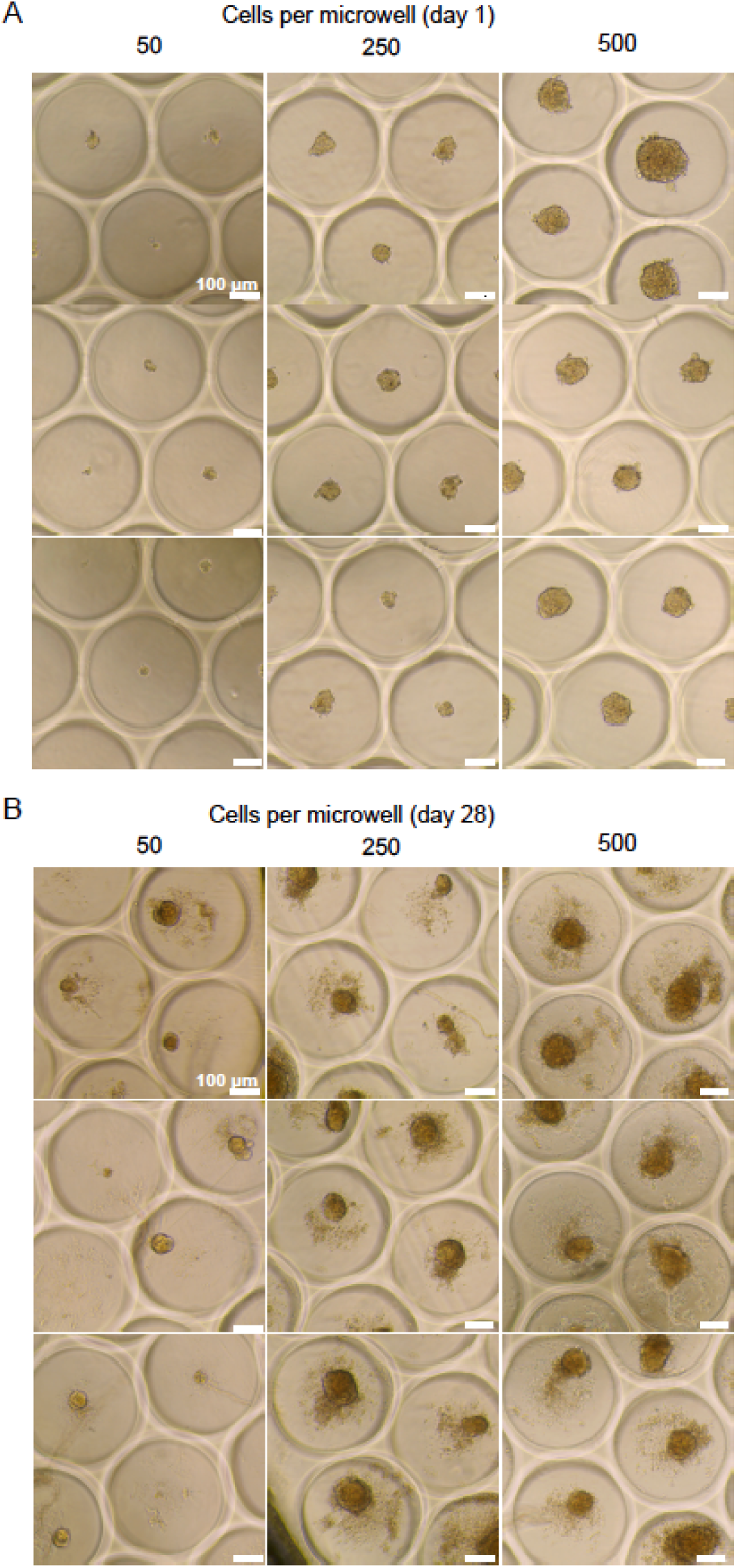
BM-MEA formation with different cell densities. Representative brightfield images of BM-MEA formed at 50, 250 and 500 cells per microwell at (A) day 1 and (B) day 28 of culture. Scale bars, 100 µm. Images are representative of 3 independent experiments.

**Fig. S2.**
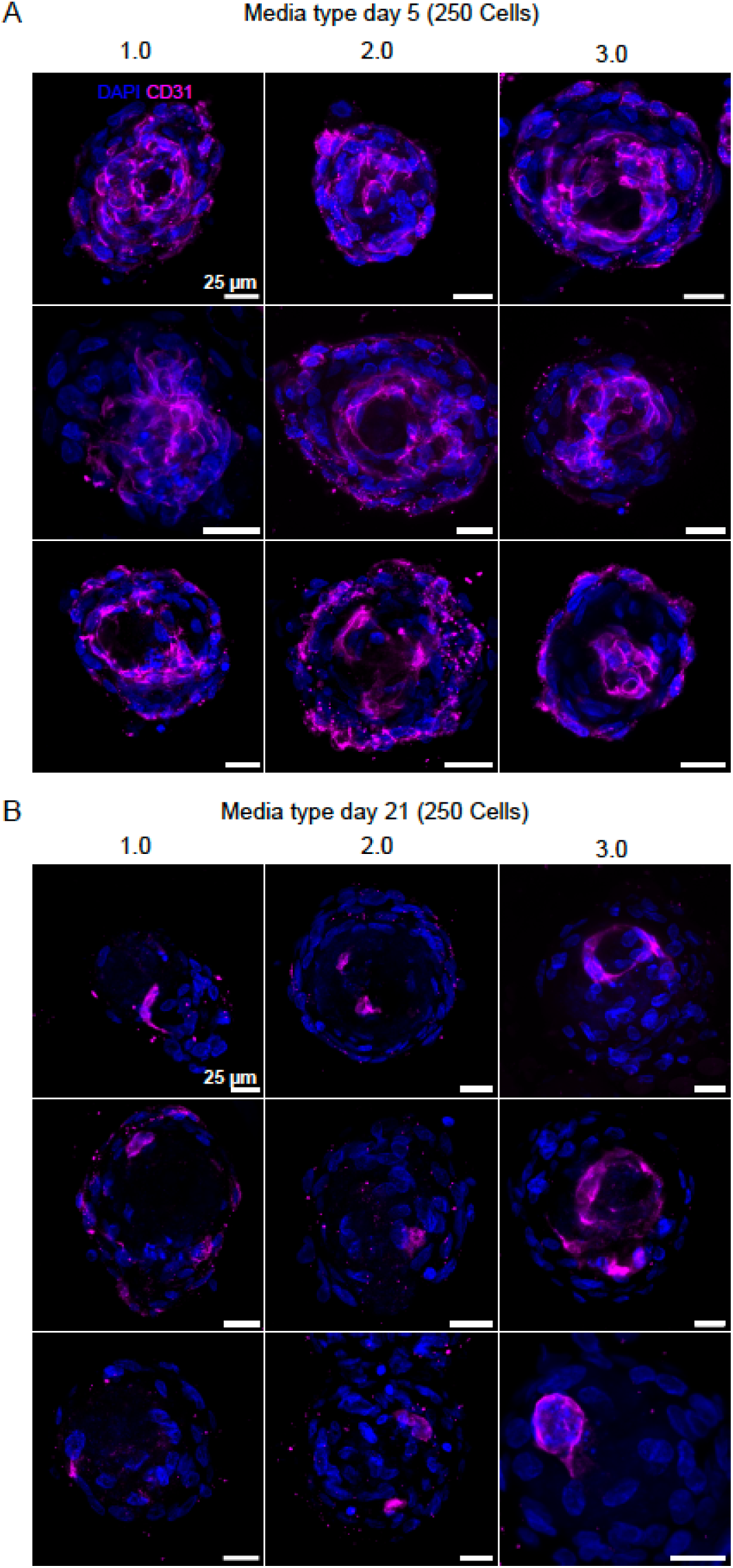
Endothelial network morphology across media conditions. Representative confocal maximum-intensity projections of BMAs formed at 250 cells per microwell and cultured in 1.0, 2.0 or 3.0 medium, showing nuclei (DAPI, blue) and CD31⁺ endothelial structures (magenta), at (A) day 5 and (B) day 21. Three independent assembloids are shown per condition and timepoint. Scale bars, 25 µm. Images are representative of 3 independent experiments.

**Fig. S3.**
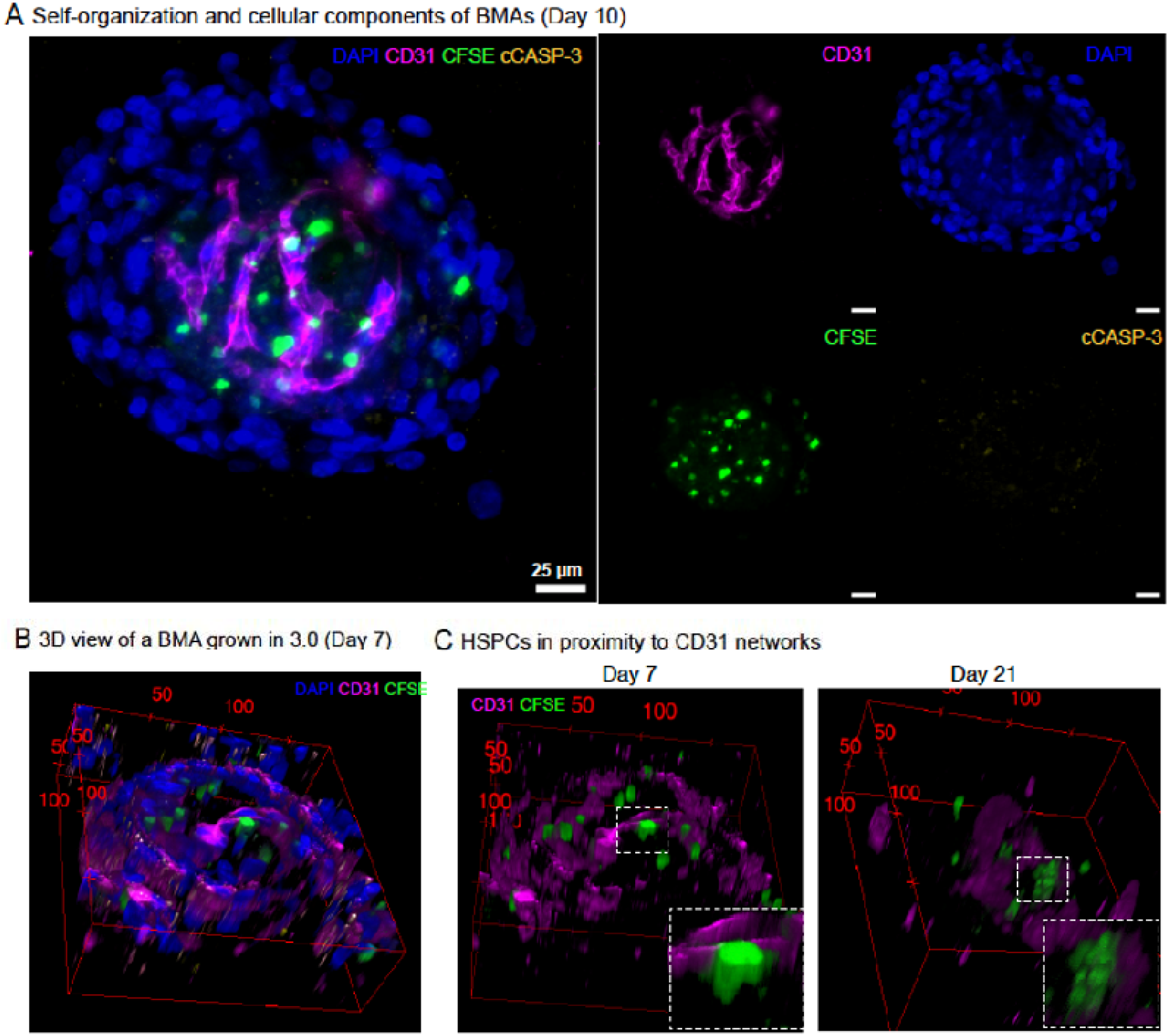
Self-organization and cellular composition of bone marrow assembloids. (A) Representative confocal image of a bone marrow assembloid after 10 days of culture showing CFSE-labelled HSPCs (green), CD31⁺ endothelial structures (magenta), nuclei (DAPI, blue) and cleaved Caspase-3 (yellow). Scale bar, 25 µm. (B) Three-dimensional reconstruction of a BMA cultured in 3.0 at day 7, showing DAPI, CD31 and CFSE. Axis ticks indicate 50 µm. (C) Three-dimensional reconstructions at days 7 and 21 showing CD31 and CFSE only, to emphasize the spatial proximity of HSPCs to endothelial structures. Dashed boxes indicate the magnified regions shown as insets. Axis ticks indicate 50 µm.

**Fig. S4.**
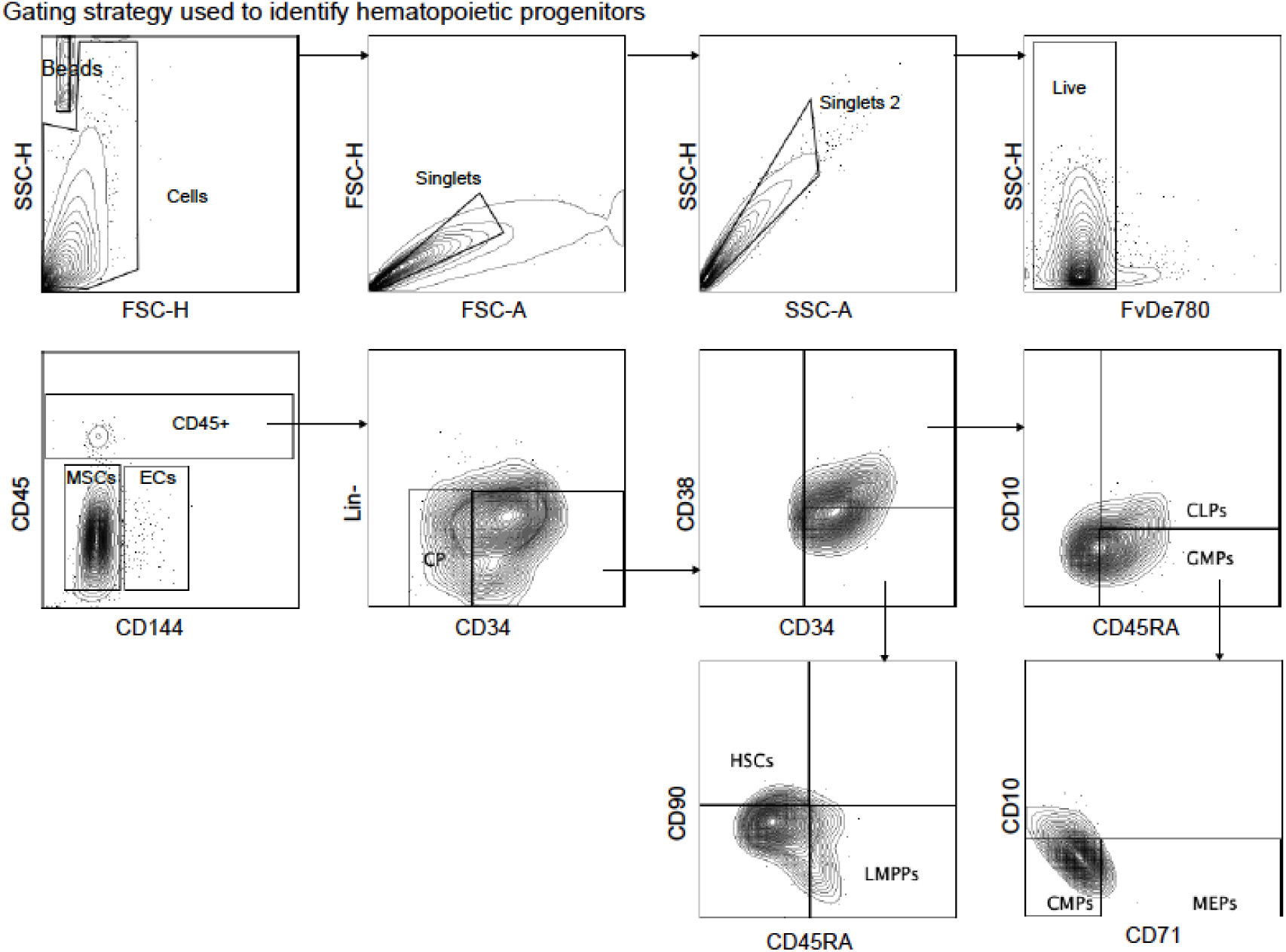
Gating strategy for spectral flow cytometry data to identify hematopoietic populations. Gating strategy used in FlowJo. CD45^+^ hematopoietic cells are gated from live singlets. Then, based on their expression of CD45RA and CD90, CD34^+^ CD38^-^ cells are classified as HSCs (CD90^+^ CD45RA^-^), MPPs (CD90^-^ CD45RA^-^), or LMPPs (CD90^-^ CD45RA^+^). CD34^+^ CD38^+^ cells are classified as CLPs (CD10+ CD45RA+), GMPs (CD10- CD45RA^+^), MEPs (CD71^+^ CD10^-^), or CMPs (CD71^-^ CD10^-^) based on their expression of CD10, CD71 and CD45RA.

**Fig. S5.**
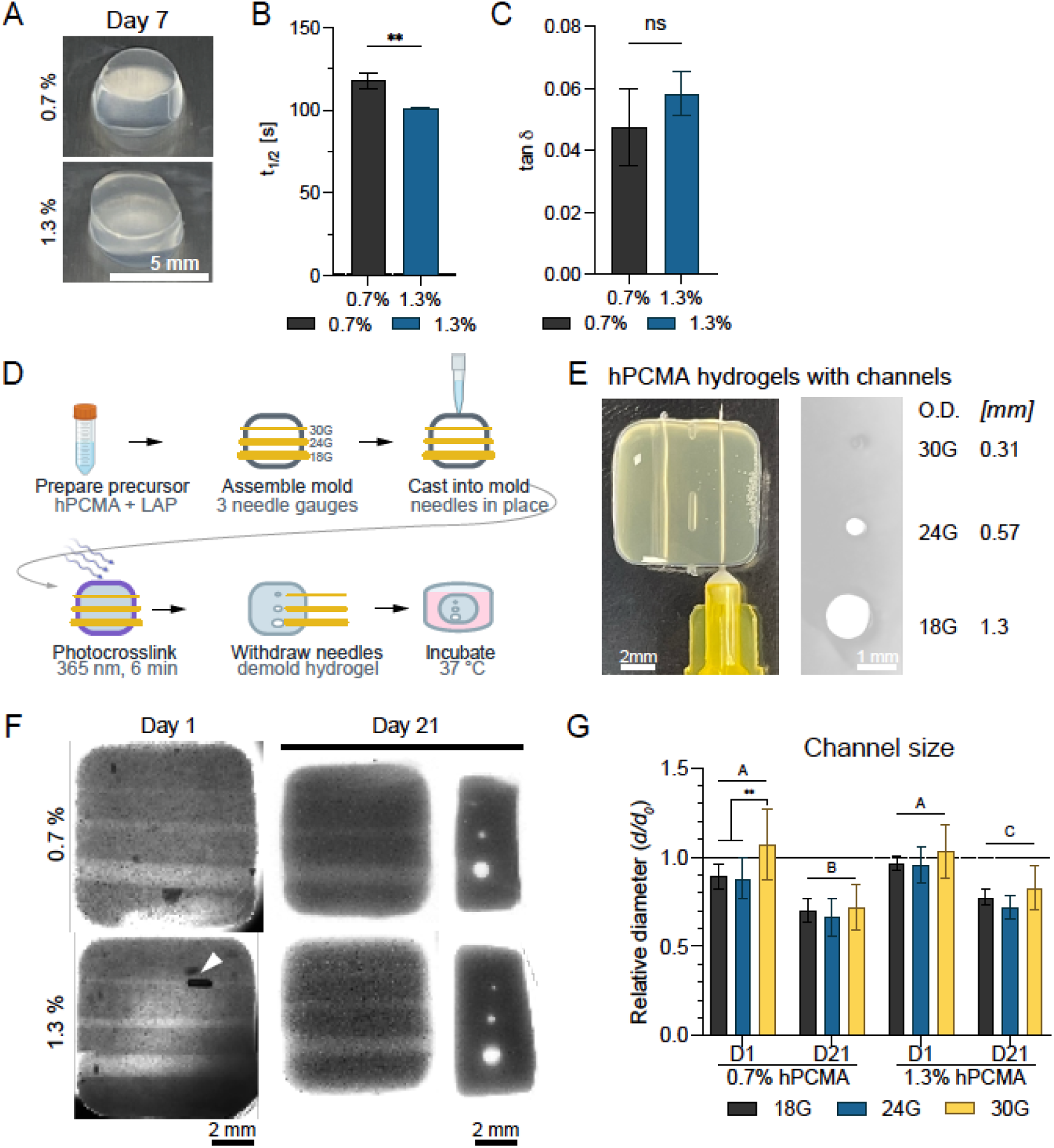
Material characterization of hPCMA hydrogels. (A) Gross photos showing gel formation using two different hPCMA concentrations, 0.7% w/v and 1.3% w/v, at day 7. Scale bar, 5 mm. (B) Half-polymerization time (t₁/₂) of 0.7% and 1.3% (w/v) hPCMA. (C) Loss tangent (tan δ) of both formulations. (D) Schematic of the channel-casting workflow: hPCMA precursor containing LAP is cast into a mold traversed by needles of three gauges, photocrosslinked, demolded and maintained in PBS at 37 °C. (E) Representative photo of a cast hPCMA hydrogel containing internal channels (left) and a transverse view of the three channels (right); nominal outer diameters of the 30G, 24G and 18G needles are indicated. Scale bars as shown. (F) Representative images of 0.7% and 1.3% (w/v) hydrogels at days 1 and 21, shown as whole gels and day 21 in transverse view. The arrowhead indicates the smaller channel. Scale bars, 2 mm. (G) Relative channel diameter (d/d₀) at days 1 and 21 for each needle gauge and both formulations, normalized to the nominal needle outer diameter. n = 6 channels per gauge per condition. Bars that do not share a letter differ significantly. Ordinary two-way ANOVA with Tukey’s multiple-comparison test, P < 0.05); **P < 0.01. Data in (B), (C) and (G) are mean ± SD; n = 3-4 per condition in (B) and (C).

## Tables

**Table S1.**
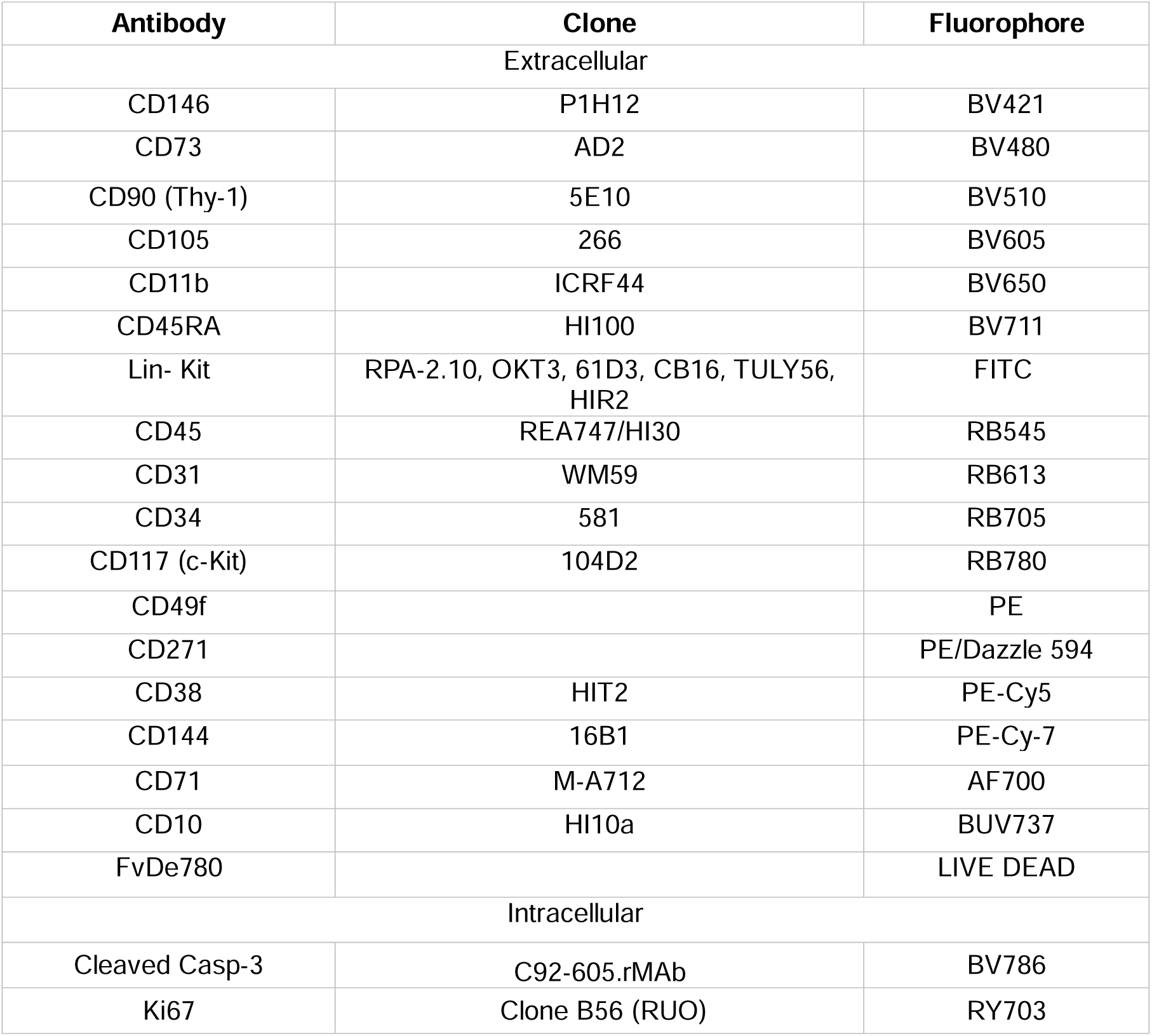
Antibodies used for spectral flow cytometry.

| **Antibody** | **Clone** | **Fluorophore** |
|---|---|---|
| Extracellular |  |  |
| CD146 | P1H12 | BV421 |
| CD73 | AD2 | BV480 |
| CD90 (Thy-1) | 5E10 | BV510 |
| CD105 | 266 | BV605 |
| CD11b | ICRF44 | BV650 |
| CD45RA | HI100 | BV711 |
| Lin- Kit | RPA-2.10, OKT3, 61D3, CB16, TULY56, HIR2 | FITC |
| CD45 | REA747/HI30 | RB545 |
| CD31 | WM59 | RB613 |
| CD34 | 581 | RB705 |
| CD117 (c-Kit) | 104D2 | RB780 |
| CD49f |  | PE |
| CD271 |  | PE/Dazzle 594 |
| CD38 | HIT2 | PE-Cy5 |
| CD144 | 16B1 | PE-Cy-7 |
| CD71 | M-A712 | AF700 |
| CD10 | HI10a | BUV737 |
| FvDe780 |  | LIVE DEAD |
| Intracellular |  |  |
| Cleaved Casp-3 | C92-605.rMAb | BV786 |
| Ki67 | Clone B56 (RUO) | RY703 |

**Table S2.** Antibodies used for immunofluorescence.

| **Antibody** | **Species Reactivity** | **Host / Isotype** | **Class** | **Company** | **Reference** | **Dilution** |
|---|---|---|---|---|---|---|
| CD31 | Human | Mouse | Monoclonal | Cell Signaling | 89C2 | 1:200 |
| Nestin | Human | Mouse | Monoclonal | Abcam | Ab22035 | 1:200 |
| cCasp3 | Human | Rabbit | Polyclonal | Cell Signaling | Ab9661 | 1:200 |

**Table S3.** List of secondary antibodies used for immunostaining experiments.

| **Target** | **Host** | **Conjugation** | **Company** | **Reference** | **Dilution** |
|---|---|---|---|---|---|
| Mouse | Donkey | A647 | ThermoFisher Scientific | A-31571 | 1:500 |
| Goat | Donkey | A568 | ThermoFisher Scientific | A-11057 | 1:500 |
| Rabbit | Donkey | A555 | ThermoFisher Scientific | A-31572 | 1:500 |

**Movie S1 (separate file).** Representative Z stack of a bone marrow assembloid after 10 days of culture showing CFSE-labelled HSPCs (green), CD31⁺ endothelial structures (magenta), nuclei (DAPI, blue) and cleaved Caspase-3 (yellow). Scale bar, 25 µm.

